# Base editing of the Ashkenazi Jewish *WFS1* p.Arg558Cys founder variant rescues neural and islet dysfunction in Wolfram syndrome

**DOI:** 10.64898/2026.11.29.769912

**Authors:** Zipeng Alex Li, Juan J. Gallardo Pinera, Christopher Lu, Rachel Reiss, Noyonika Mukherjee, Tai Le, Jeffrey R. Millman, Maria S. Remedi, Samagya Banskota, Fumihiko Urano

## Abstract

Wolfram syndrome is an autosomal recessive disorder in which biallelic *WFS1* pathogenic variants disrupt endoplasmic reticulum (ER) calcium handling and stress signaling, causing pancreatic β-cell failure, vision loss, and progressive neurodegeneration. Despite its well-defined genetic etiology, no disease-modifying therapy is currently available. In the Washington University International Registry and Clinical Study cohort of 33 individuals homozygous for the Ashkenazi Jewish WFS1 founder allele c.1672C>T (p.Arg558Cys), the median recorded ages at onset of diabetes and optic atrophy were 24.5 and 29.5 years, respectively, compared with 5.35 and 12 years in individuals with other biallelic WFS1 variants. This later onset suggests a potential window for therapeutic intervention. Here we show that a single treatment with engineered virus-like particles (eVLPs) delivering an adenine base editor corrects the p.Arg558Cys variant and rescues disease-associated dysfunction in neural and islet models derived from patient-specific induced pluripotent stem cells (iPSCs). Following guide RNA screening, we packaged the selected guide RNA with either ABE7.10 or ABE8e into eVLPs and treated patient-derived iPSCs, as well as neural progenitor cells (NPCs) and islets differentiated from these iPSCs, without clonal enrichment. ABE7.10 corrected approximately 50% of target alleles in iPSCs, 85% in NPCs and approximately 40% in islets. Compared with ABE8e, ABE7.10 produced markedly less bystander editing and lower observed editing at 47 nominated off-target sites. Corrected NPCs and induced neurons showed reduced apoptosis and oxidative stress with improved mitochondrial function, and NPC transcriptomes and basal unfolded protein response activity shifted toward the healthy reference. Islets from two donors with established diabetes regained glucose-evoked calcium responses and insulin secretion. These findings establish preclinical proof of concept for allele-specific correction of the *WFS1* p.Arg558Cys founder variant and provide a rationale for genetic screening and companion diagnostic development to identify individuals who may benefit from a future targeted therapy.

**Highlights:**

- A single eVLP treatment corrects the Ashkenazi Jewish WFS1 p.Arg558Cys founder variant.
- Allele correction improves survival and mitochondrial function in patient-derived neural progenitor cells and neurons.
- Gene-edited islets differentiated from iPSCs of patients with diabetes regain glucose-stimulated insulin secretion.
- ABE7.10 achieves greater functional rescue with less bystander and off-target editing than ABE8e.

**eTOC blurb:** Li et al. show that a single exposure to engineered virus-like particles carrying an adenine base editor corrects the Ashkenazi Jewish WFS1 c.1672C>T founder variant in patient-derived cells. Correction improves cell survival, mitochondrial function, and endoplasmic reticulum calcium handling in neural lineages and glucose-stimulated insulin secretion in islets differentiated from patient-derived iPSCs, providing a foundation for targeted therapy for Wolfram syndrome in a genetically identifiable population.

Graphical abstract
Functional rescue of WFS1 p.Arg558Cys in patient-derived cells via base editing.
Conceptual overview of *WFS1* at mitochondria-associated endoplasmic reticulum membranes and delivery of a corrective adenine base editor in engineered virus-like particles (eVLPs). The schematic connects the variant with the mitochondrial, redox and endoplasmic reticulum calcium phenotypes examined in patient-derived cells; arrows indicate the proposed relationships and measured readouts.

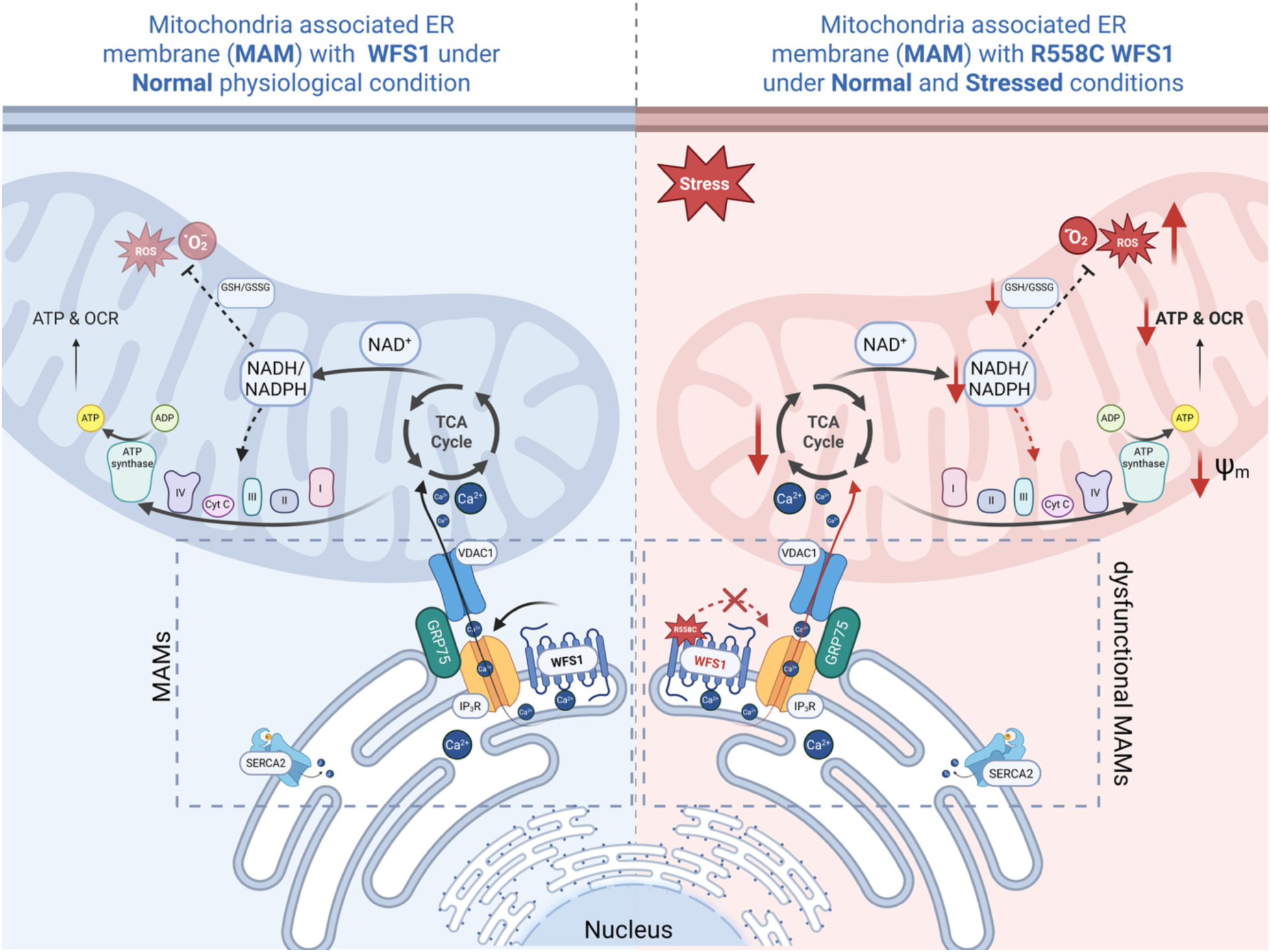

## Introduction

Wolfram syndrome is an autosomal recessive disorder caused by biallelic pathogenic variants in *WFS1*, which encodes wolframin, a multi-pass endoplasmic reticulum (ER) membrane protein that also localizes to mitochondria-associated ER membranes^1–4^. Wolframin supports ER calcium handling and ER-to-mitochondrial calcium transfer, contributes to vesicular trafficking, and restrains the unfolded protein response (UPR), in part by negatively regulating activating transcription factor 6 (ATF6), one of the three canonical UPR sensors^5–7^. Its loss produces chronic ER stress, mitochondrial dysfunction, oxidative stress and apoptosis, and the cells that fail first carry the highest secretory and metabolic demand: pancreatic β cells, retinal ganglion cells and other neurons^3,8,9^. This pattern of cellular vulnerability is reflected in the clinical course, beginning with insulin-requiring, autoantibody-negative diabetes in the first decade and optic atrophy in early adolescence, followed by arginine vasopressin (AVP) deficiency, sensorineural hearing loss and progressive brainstem and cerebellar degeneration, with death commonly in the third or fourth decade^9–11^. No disease-modifying therapy is currently available, and care remains symptomatic. Therapeutic approaches under investigation include chemical chaperones and ER proteostasis modulators, which act on cellular dysfunction downstream of the genetic lesion rather than on the lesion itself^12,13^. Direct correction of the causal variant could provide a durable therapeutic strategy, particularly if achieved before substantial loss of vulnerable cells.

The Ashkenazi Jewish founder allele *WFS1* c.1672C>T (p.Arg558Cys) is a promising target for therapeutic gene correction. The variant has an allele frequency of 1.04% in the Ashkenazi Jewish genome dataset and 1.37% in the corresponding exome dataset in gnomAD, against 0.007% and 0.008% in non-Finnish Europeans, which is approximately one carrier in 40 to 50 individuals^12,14^. Its recurrence creates an opportunity to develop a shared corrective strategy for a larger, genetically defined patient population. Studies have associated homozygosity with later-onset diabetes, less frequent optic atrophy, and little AVP deficiency or hearing loss^12,15,16^. Therefore, this later clinical presentation may offer a window for intervention before irreversible functional loss.

Base editing, and in particular the adenine base editor (ABE), offers an opportunity for precise correction of pathogenic variants through A•T-to-G•C conversion, without double-strand breaks or donor DNA templates, and remains active in post-mitotic cells^17–20^. Base editing has corrected disease-causing variants in cellular and animal models, and has since entered clinical investigation^21–23^. Importantly, correction at the endogenous *WFS1* locus restores the native coding sequence, preserves endogenous transcriptional and post-transcriptional regulation, and avoids the supraphysiological expression that gene supplementation can produce^24^. Because affected individuals share the same founder variant, one guide RNA and editor combination could serve every patient carrying this allele, so optimization and specificity testing would need to be performed only once, streamlining preclinical development. Variant-specific correction is also being developed for other pathogenic *WFS1* alleles, many of which are found in individual families or only a small number of patients^15,25^. In contrast, targeting the founder allele could allow a single editing strategy to benefit a larger group of patients.

Previous studies established that restoring wolframin can improve disease-associated cellular phenotypes. In separate studies, nuclease-mediated correction of patient iPSCs followed by clonal selection and expansion produced β cells that reversed diabetes in mice, while expression of wolframin *in trans* in patient-derived neurons restored mitochondrial function and cell viability^3,26,27^. Building on these findings, transient delivery of base editor machinery offers a route to endogenous correction without introducing an editor-encoding transgene. Supplying the editor as a ribonucleoprotein (RNP) is designed to limit the duration of editing activity and may reduce the risk of genomic integration and of off-target editing^28^. Engineered virus-like particles (eVLPs) enable this approach by packaging base editor proteins with their guide RNAs and delivering active RNP complexes to primary cells and tissues *in vivo*^28,29^. However, whether a single transient eVLP treatment can correct the Ashkenazi Jewish *WFS1* p.Arg558Cys founder allele and restore function in bulk, unselected patient-derived neural and pancreatic models remains to be established.

Here, we developed an eVLP-based adenine base editing strategy to correct the recurrent Ashkenazi Jewish *WFS1* c.1672C>T (p.Arg558Cys; R558C) founder variant in patient-derived models of neural and pancreatic lineages. We screened SpCas9 and SaCas9-KKH guide RNAs against three adenine base editors, packaged the selected guide with ABE7.10 or ABE8e in eVLPs, and transiently treated unselected patient iPSCs, iPSC-derived neural progenitor cells, mature neurons, and stem cell-derived islets, without clonal enrichment at any stage. A single treatment corrected a substantial fraction of target pathogenic alleles in each patient-derived model. Neural progenitor cells from donors with no recorded Wolfram manifestations at the time of collection already exhibited disease-associated abnormalities, indicating that measurable cellular dysfunction precedes clinical onset. In these cells, correction reduced apoptotic vulnerability and improved mitochondrial function, redox balance and releasable ER calcium, lowered basal unfolded protein response activity, and shifted the global transcriptional profile toward the healthy control both under basal conditions and following ER stress. Most of these restorative effects were retained following cortical neuronal differentiation, highlighting that functional rescue extends to a differentiated neuronal state rather than being a property of the progenitor stage alone. To evaluate correction in cells from symptomatic donors, we treated stem cell-derived islets from donors with established diabetes, in which correction improved glucose-evoked calcium signaling and insulin secretion. We further characterized editing specificity through systematic assessment of bystander and off-target editing, which identified ABE7.10 as the more suitable candidate for clinical development. Together, these findings show that a single transient delivery of a base editor ribonucleoprotein can correct a recurrent *WFS1* founder variant in unselected patient-derived cells and rescue disease-associated functional phenotypes across both affected lineages. These findings provide a foundation for population-directed base-editing therapy for Wolfram syndrome and potentially for other monogenic syndromic forms of diabetes with multi-organ presentation.

## Results

### p.Arg558Cys homozygotes show later recorded onset of major Wolfram manifestations

To place correction of the Ashkenazi Jewish-associated *WFS1* c.1672C>T (p.Arg558Cys) allele in clinical context, we reviewed Washington University Wolfram Clinic and registry records and reviewed available histories against electronic medical records. The analysis included 33 p.Arg558Cys homozygotes, 11 compound heterozygotes carrying p.Arg558Cys, and 151 participants with other (non-p.Arg558Cys) biallelic *WFS1* variants, hereafter the classical *WFS1* group (Figure 1A,B). Denominators for each feature include only participants with a documented status for that specific feature. Diabetes was recorded in 16 of 27 homozygotes (59%), 9 of 10 compound heterozygotes (90%) and 112 of 126 participants in the classical *WFS1* group (89%). Optic atrophy was recorded in 21 of 28 (75%), 10 of 10 (100%) and 110 of 123 (89%), respectively. These were the most frequently documented major manifestations in all three groups.

**Figure 1.**
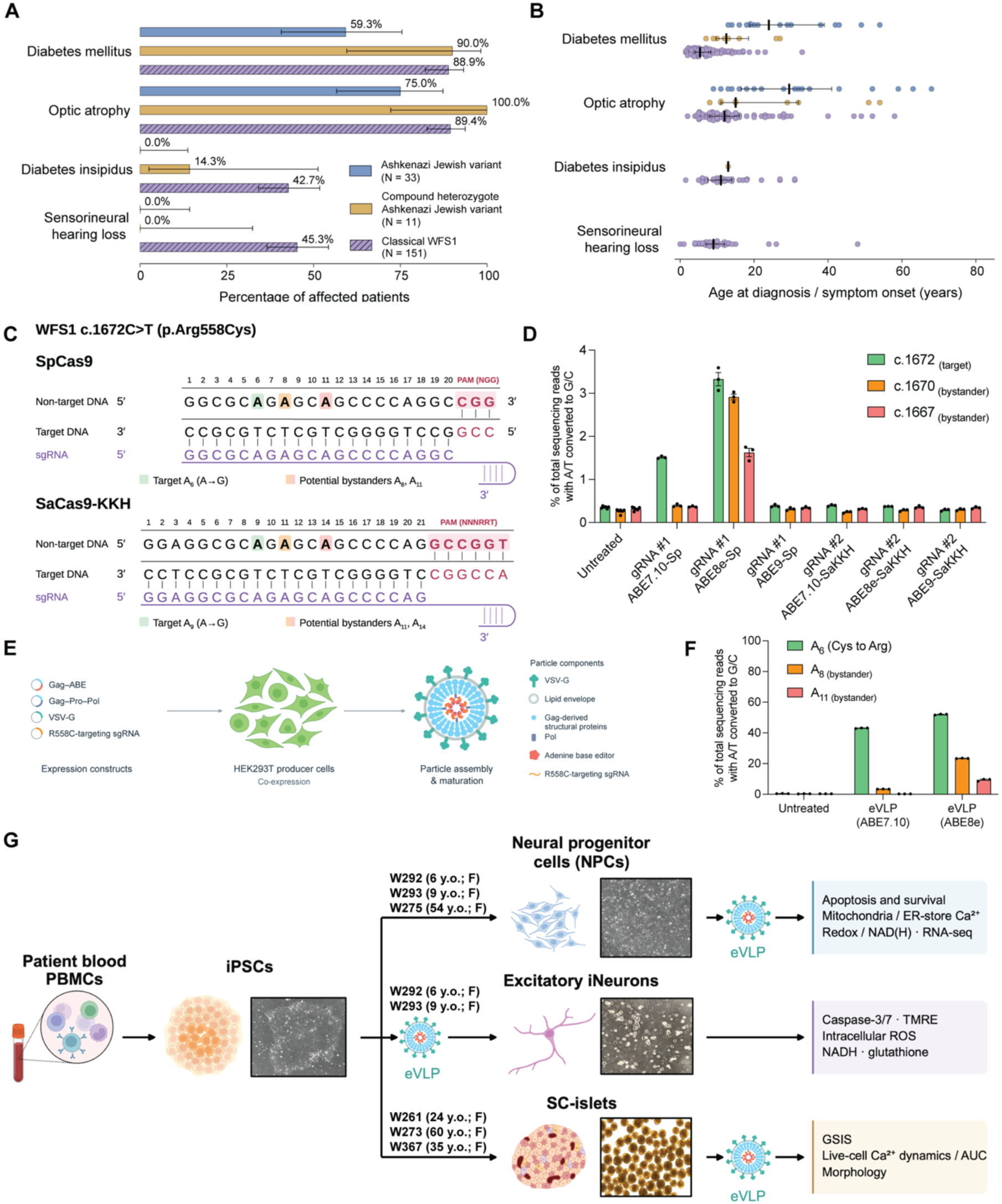
Clinical course, editing strategy and patient-derived models for *WFS1* p.Arg558Cys. A, Prevalence of the indicated clinical features in participants homozygous for *WFS1* p.Arg558Cys, compound heterozygous for p.Arg558Cys, or carrying other *WFS1* variants. Feature-specific denominators include only participants with a recorded status in the Washington University Wolfram registry. Available records were cross-checked against electronic medical records. B, Age at symptom onset or diagnosis for the clinical features shown in A. Each point is one participant with an available age in the registry or electronic medical record; medians and sample sizes are indicated in the panel. C, SpCas9 and SaCas9-KKH guide designs at the *WFS1* c.1672C>T locus, showing the corrective adenine, potential bystander adenines and protospacer-adjacent motifs. D, iPSC transfection screen of the SpCas9 and SaCas9-KKH guides paired with ABE7.10, ABE8e or ABE9. Target and bystander conversion frequencies are shown for each guide–editor combination. Each point represents an independent transfection experiment followed by sequencing (n = 3). Mock controls received either the sgRNA or base-editor plasmid alone. The SpCas9 guide was selected for eVLP packaging and delivery. E, Production of editor–guide RNA ribonucleoproteins in eVLPs and the particle-delivery strategy used in patient-derived cells. F, Target and bystander editing in W293 iPSCs homozygous for *WFS1* p.Arg558Cys after a single 48-h exposure to ABE7.10 or ABE8e eVLPs, followed by bulk expansion without selection or single-cell cloning. Points represent three independent editing experiments followed by sequencing (n = 3); untreated cells received mock-treatment media without functional eVLPs. G, Reprogramming of patient blood cells to iPSCs and differentiation into neural progenitor cells (NPCs), excitatory cortical iNeurons and stem cell-derived islets (SC-islets), with the corresponding eVLP treatment and functional readouts in each model.

Among affected participants, the median recorded age at diabetes onset was 24 years in homozygotes, 12.5 years in compound heterozygotes and 5.35 years in the classical *WFS1* group. The corresponding medians for optic atrophy were 29.5, 15 and 12 years. No diabetes insipidus (0 of 24) or Wolfram-related sensorineural hearing loss (0 of 23) was recorded among assessed homozygotes, compared with 50 of 117 (43%) and 53 of 117 (45%), respectively, in the classical *WFS1* group. Recorded ages across all 17 clinical fields surveyed, and the individual ages underlying the four major features, are shown separately (Figure S7A,B). Because the data are cross-sectional and limited to participants with available documentation, they do not capture longitudinal progression or lifetime penetrance. Nevertheless, they place p.Arg558Cys homozygotes at the milder end of the Wolfram syndrome spectrum, with lower documented penetrance of the major manifestations and onset delayed by roughly two decades relative to the classical *WFS1* group. If homozygotes are identified early, this later presentation could in principle widen the interval during which pancreatic and neural cells might be corrected before substantial functional loss.

In this study, we used iPSC lines from six donors homozygous for p.Arg558Cys, sampled at ages 6–60 years (Table 1). W292 and W293 were siblings sampled at ages 6 and 9 years, with no recorded Wolfram manifestations at collection. The four adult donors—W261, W367, W275 and W273—all had diabetes, and three had optic atrophy. Neural studies used W292 and W293 to assess disease-associated abnormalities and functional rescue in NPCs and differentiated cortical neurons. Additional NPC assays in W275, whose donor had both diabetes and optic atrophy, assessed whether rescue extended to a symptomatic donor background (Figure S3). Islet studies used W261 and W273, whose donors developed diabetes at ages 20 and 54 years, to evaluate correction and recovery of glucose-evoked calcium signaling and insulin secretion. Line allocation reflected differentiation reproducibility, so these experiments assessed consistency across donor backgrounds without formally comparing donor ages.

**Table 1.** Clinical characteristics of patient iPSC donors. Six donor lines recorded as homozygous for *WFS1* c.1672C>T (p.Arg558Cys) are shown. DM, diabetes mellitus; OA, optic atrophy; DI, diabetes insipidus; F, female. “No” denotes an explicitly recorded negative finding.

| **iPSC line** | **Age (y); sex** | **DM (onset, y)** | **OA (onset, y)** | **DI** | **Hearing loss** | **Other neurologic / autonomic findings** |
|---|---|---|---|---|---|---|
| W292 | 6; F | No | No | No | No | No reported symptoms |
| W293 | 9; F | No | No | No | No | No reported symptoms |
| W275 | 54; F | Yes (49) | Yes (52) | No | No | No reported symptoms |
| W261 | 24; F | Yes (20) | Yes (20) | No | No | No reported symptoms |
| W273 | 60; F | Yes (54) | No | No | No | No reported symptoms |
| W367 | 35; F | Yes (21) | Yes (31) | No | No | No reported symptoms |

### Single eVLP delivery achieves efficient bulk correction of patient iPSCs

We designed SpCas9 and SaCas9-KKH guides targeting the pathogenic adenine at the p.Arg558Cys locus and screened each design with ABE7.10, ABE8e and ABE9 in patient iPSCs using plasmid transfection in stem cells (Figure 1C,D). Although overall transfection and editing efficiency was lower, SpCas9 guide 1 produced the highest target conversion in iPSCs, approximately 5- to 10-fold above the untreated baseline, whereas SaCas9-KKH gave no detectable correction above background; guide 1 was therefore advanced with ABE7.10 and ABE8e for further testing. To maximize delivery efficiency, we next employed eVLPs, which have been shown to deliver base editors effectively to primary cells and tissues^28^ (Figure 1E). After a single 48-h eVLP-ABE treatment, W293 iPSCs yielded approximately 44% correction of the target base with ABE7.10 and 51% with ABE8e in bulk cultures expanded without selection or cloning (Figure 1F). However, given its higher catalytic activity and wider editing window^30^, ABE8e resulted in higher bystander editing at A_8_ (approximately 32% versus 3% with ABE7.10) and A_11_ (approximately 7% versus undetectable with ABE7.10). Classifying individual sequencing reads by editing haplotype showed approximately 2-fold higher editing purity with ABE7.10 than with ABE8e in these iPSCs (Figure S1A), with a larger difference in NPCs (Figure S1B) quantified below. On the reference *WFS1* transcript, these bystander edits encode the missense substitutions p.Leu557Pro and p.Leu556Pro, respectively, whose predicted structural consequences differ and are examined below; their effects on wolframin function were not measured directly. The same editing profile was reproduced in iPSCs from the sibling donor W292 (Figure S2A). Given their distinct editing profiles, we carried both editors forward for all subsequent functional studies.

We next built the patient iPSC-derived model workflow around the pancreatic and neural tissues most affected in Wolfram syndrome, to assess the functional consequences of gene editing in the cell types our clinical findings implicate (Figure 1G). Patient iPSCs were differentiated into neural progenitor cells (NPCs), induced excitatory cortical neurons (iNeurons) and stem cell-derived islets (SC-islets), with representative morphology for each model shown separately (Figure S4A–D). To capture lineage-specific responses to a single transient intervention, we edited NPCs directly with eVLPs, whereas iNeurons and SC-islets were edited at a defined developmental stage: iPSCs before neuronal induction for iNeurons, and stage-6 cultures for SC-islets. Together, these models provide a platform for testing a one-time gene editing therapy that could be translated to benefit the Ashkenazi Jewish Wolfram syndrome population.

### Both editors correct p.Arg558Cys and reduce apoptotic vulnerability in patient NPCs

Direct eVLP treatment of W293 NPCs produced approximately 85% on-target editing with ABE7.10 and 95% with ABE8e in bulk cultures after a single 48-h treatment (Figure 2A). As in iPSCs, the higher on-target efficiency of ABE8e came at the cost of substantially more bystander editing, at A_8_ (approximately 87% versus 7% with ABE7.10) and A_11_ (approximately 40% versus undetectable with ABE7.10). The sibling NPC line derived from W292 reproduced this editing outcome (Figure S2B).

**Figure 2.**
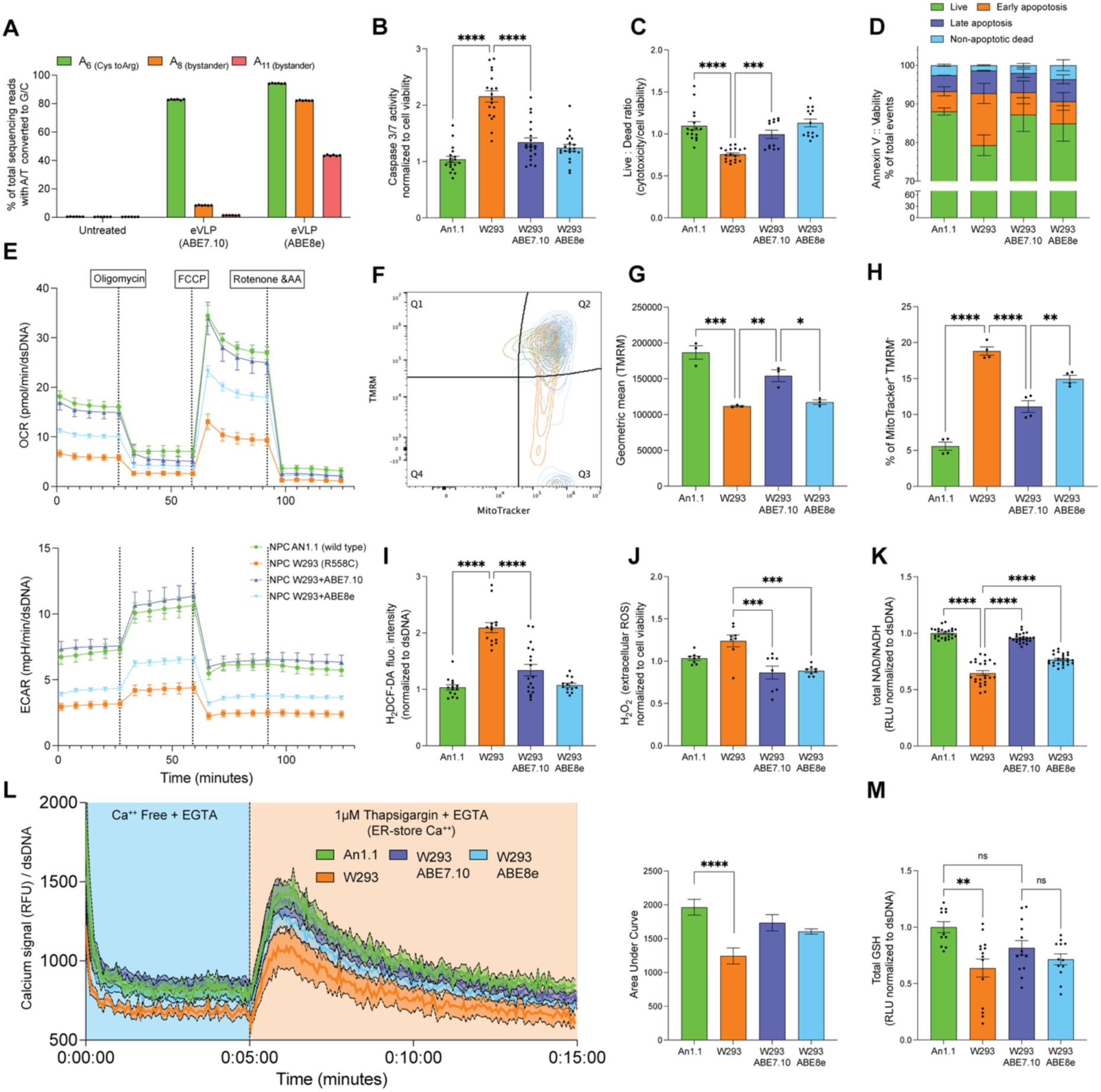
Base editing and functional rescue in W293 NPCs. A, Target-site correction and conversion at the two indicated bystander adenines in untreated W293 NPCs and bulk populations treated with ABE7.10 or ABE8e eVLPs. Six independently treated cultures were sequenced per condition (n = 6). B,C, Caspase-3/7 activity normalized to matched viability fluorescence measured with the GF-AFC substrate (B), and the live-to-dead ratio of GF-AFC viability fluorescence to bis-AAF-R110 cytotoxicity fluorescence in the same well (C). Four independent NPC differentiations each contributed independently grown cultures, giving 12 to 20 biological cultures per condition. D, Annexin V and viability-dye fractions among gated single cells, classified as live, early apoptotic, late apoptotic/dead and Annexin V-negative dead populations. Bars show mean ± s.e.m. from three biological samples per condition (n = 3). E, Oxygen-consumption rate (OCR) and extracellular-acidification rate (ECAR) during the Seahorse mitochondrial stress test after sequential oligomycin, FCCP and rotenone/antimycin A injection. Rates were normalized to dsDNA measured in the same wells. Three independent NPC differentiations contributed four biological cultures per condition in each run (total n = 12 per condition). F–H, Representative TMRM and MitoTracker flow-cytometry contour plot with mitotracker signal on the x-axis and TMRM channel on the y-axis (F), with the TMRM geometric mean (G) and MitoTracker-positive, TMRM-positive fraction (H). Quantifications show three biological samples per condition (n = 3); the contour plot is representative. I–K, Intracellular H₂DCFDA fluorescence (I), extracellular H₂O₂ (J) and total cellular NAD (NAD⁺ + NADH; K), normalized to dsDNA or viability as indicated and expressed relative to the non-isogenic healthy comparator AN1.1. Across at least two independent NPC differentiations, the assay-specific biological sample size ranged from 6 to 20 per condition. L, Cytosolic calcium recordings during a calcium-free baseline (HBSS with EGTA) followed by 1 μM thapsigargin in calcium-free buffer, with the corresponding area under the curve. Cytosolic calcium was reported by the fluorogenic indicator Calbryte 520 AM; relative fluorescence units were normalized to cellular dsDNA and plotted against time. Total of biological replicates n=7 plotted. M, Cellular glutathione assay signal normalized to dsDNA. Three independent NPC differentiations contributed 6 to 12 independently grown cultures per condition. AN1.1 is a non-isogenic healthy comparator. Points and plot annotations show the observations available for each comparison. Data are mean ± s.e.m. where plotted. For the GraphPad Prism comparisons shown, NS (not plotted), *P* > 0.05; *P ≤ 0.05; **P ≤ 0.01; ***P ≤ 0.001; ****P ≤ 0.0001.

We next classified individual sequencing reads by editing haplotype to determine the overall editing purity (Figure S1B and S2C). The two editors produced almost inverse allele distributions. In W293 NPCs, ABE7.10 corrected 82.9% of alleles, and 73.4% of reads carried only the intended p.Arg558Cys correction, so 89% of corrected alleles were free of bystander edits. ABE8e corrected more alleles in total, 94.6%, but only 9.3% of reads carried the correction alone, while 44.1% carried one bystander conversion (A_8_) and 41.2% carried two (A_8_ and A_11_), leaving 10% of corrected alleles bystander-free. The proportion of bystander-free corrected alleles was therefore approximately 9-fold higher with ABE7.10. The sibling line W292 showed a similar pattern, at 65.0% versus 16.9% correction-only reads. Because many ABE8e-corrected alleles also encode p.Leu557Pro, p.Leu556Pro or both, a higher overall conversion does not translate into a higher proportion of wild-type protein. These classes describe haplotypes of sequenced molecules rather than individual cells.

Because the single-bystander class carries A_8_ while the two-bystander class carries both A_8_ and A_11_, these haplotypes encode different proteins, and we asked whether the two substitutions carry equivalent structural cost. We modeled wolframin residues 527–581, which span transmembrane helices 6 and 7 and the cytosolic loop containing the edited positions (Figure S8A), with AlphaFold 3 and estimated the change in folding free energy of each substitution with FoldX (Figure S8B). p.Leu557Pro, encoded by A_8_ conversion, fell within the approximately 0.5 kcal/mol accuracy of the method (ΔΔG 0.32 ± 0.20 kcal/mol), whereas p.Leu556Pro, encoded by A_11_ conversion, was destabilizing (1.55 ± 0.05 kcal/mol), and the double substitution was indistinguishable from p.Leu556Pro alone (1.30 ± 0.05 kcal/mol). Pathogenic p.Arg558Cys was mildly destabilizing in the same fragment (0.84 ± 0.001 kcal/mol) (Figure S8C). These predictions indicate that bystander substitutions at this locus are not energetically equivalent, with the predicted cost carried by conversion at A_11_ rather than by the number of bystander conversions. Because A_11_ conversion was largely restricted to ABE8e, a larger share of ABE8e-corrected than ABE7.10-corrected alleles is predicted to encode a destabilized protein.

We next evaluated whether the efficient correction seen in NPCs translates into functional benefit, starting with caspase-3/7 activity as a readout of apoptotic susceptibility. Untreated W293 NPCs exhibited 2.1-fold higher viability-normalized caspase-3/7 activity than the non-isogenic healthy control AN1.1 (Figure 2B). Editing with either base editor reduced this signal from approximately 2.1-fold to 1.3-fold, matching the level seen in AN1.1 controls, and this was also accompanied by a higher live-to-dead ratio (Figure 2B,C), indicating improved cell survival. To resolve the stage of apoptosis rather than total caspase activity, we also performed Annexin V flow cytometry, which showed a larger early-apoptotic fraction in untreated W293 cells (approximately 13–14%) than in AN1.1 (approximately 5%); the fraction was approximately 5–6% after either editor, with a corresponding increase in live cells (Figure 2D). The elevated caspase-3/7 signal and its reduction after editing were reproduced in NPCs from the sibling line W292 and from the adult symptomatic donor W275, underscoring the robustness of the therapeutic effect across independent patient lines (Figure S2D and S3A,B). Together, these results show that eVLP delivery achieves efficient base editing in patient NPCs, and that genetic correction substantially reduces apoptotic vulnerability in three distinct donor lines.

### Correction improves mitochondrial activity, redox balance and ER calcium release in NPCs

Because wolframin acts at mitochondria-associated ER membranes, we examined metabolic activity, mitochondrial polarization and releasable ER calcium alongside the survival phenotype. Untreated W293 NPCs showed lower oxygen-consumption rates (OCR) at baseline and throughout all phases of the mitochondrial stress test, including the oligomycin, FCCP and rotenone/antimycin A phases (Figure 2E). Extracellular acidification rates (ECAR) were also lower throughout the assay, with no compensatory rise in glycolytic acidification to offset the depressed OCR. In contrast, the OCR and ECAR profiles of ABE7.10-treated cells approached those of the healthy AN1.1 control, whereas ABE8e-treated cells were generally intermediate (Figure 2E and S2E,F), indicating that correction restored oxidative metabolism more completely with ABE7.10 than with ABE8e. Because plate-based membrane-potential assays report a well average and mitochondrial heterogeneity exists in cells, we used flow cytometry to resolve mitochondrial membrane potential per cell and to index it to its own mitochondrial content; this showed a parallel rise after correction in both the TMRM geometric mean and the MitoTracker-positive, TMRM-positive fraction (Figure 2F–H), and plate-based TMRE measurements gave the same direction in W293 and in the adult symptomatic donor W275 (Figure S1C and S3C). These data indicate that a single editing treatment restores both basal respiration and mitochondrial membrane potential in patient NPCs.

We next measured intracellular reactive oxygen species (ROS) and, consistent with the mitochondrial dysfunction above, the signal was 2-fold higher in untreated W293 NPCs and fell to near-normal levels after base editor correction (Figure 2I). Extracellular H₂O₂ signals also decreased in edited cultures (Figure 2J). Total cellular NAD (NAD⁺ + NADH), which was lower in untreated patient NPCs, increased toward the healthy level, with the larger increase after ABE7.10 (Figure 2K). The cellular glutathione assay signal was lower in untreated W293 cells and trended upward after ABE7.10 toward the healthy control, although the edited-versus-untreated comparison was not significant (Figure 2M).

Having shown that mitochondrial respiration and redox balance improved after correction, we examined whether ER calcium handling was also restored. To isolate the releasable ER store, extracellular Ca²⁺ and Mg²⁺ were chelated with EGTA, so that the cytosolic rise evoked by 1 μM thapsigargin reports ER release rather than entry across the plasma membrane^31^. Untreated W293 NPCs displayed approximately 60% of the integrated calcium signal seen in the healthy AN1.1 control, and this response increased toward near-healthy levels after base editing with either editor (Figure 2L). A comparable deficit, and its improvement after correction, were also observed in NPCs derived from the symptomatic donor W275 (Figure S3D,E). The full recording, which covers the calcium-containing baseline, store depletion in calcium-free buffer and calcium readdition (SOCE phase), is also provided (Figure S1H).

Collectively, these measurements show that a single ABE-eVLP-mediated correction of the p.Arg558Cys allele improves mitochondrial function, ER calcium handling and oxidative balance. The same ordering between untreated and corrected cultures was retained when the assays were repeated under 24-h thapsigargin-induced ER stress to mimic the ER stress seen in the disease state (Figure S1D–G), indicating that the benefit of correction persists when the cells are challenged with a pharmacological ER stressor.

### Editing lowers basal UPR activity and improves the transcriptional response to acute ER stress

We next asked whether these improvements in cellular function were accompanied by changes in gene expression. We performed bulk RNA sequencing on NPCs from untreated W293, ABE7.10-edited W293, ABE8e-edited W293 and the healthy reference line AN1.1, under basal conditions and after acute ER stress induced by thapsigargin or tunicamycin, retaining 20,644 expressed genes across 40 RNA-seq libraries (Figure 3 and S5). We first examined gene expression in the absence of an ER stressor. In the baseline volcano plots, ABE7.10 editing decreased expression of *HERPUD1*, *CHAC1* and *CASP8* and increased expression of *BCL2* (Figure 3A). Each change opposed the difference between untreated W293 and AN1.1, indicating that editing countered basal expression changes in genes associated with ER stress and apoptosis. These labeled genes illustrate changes across stress and survival programs rather than uniform normalization of every gene.

**Figure 3.**
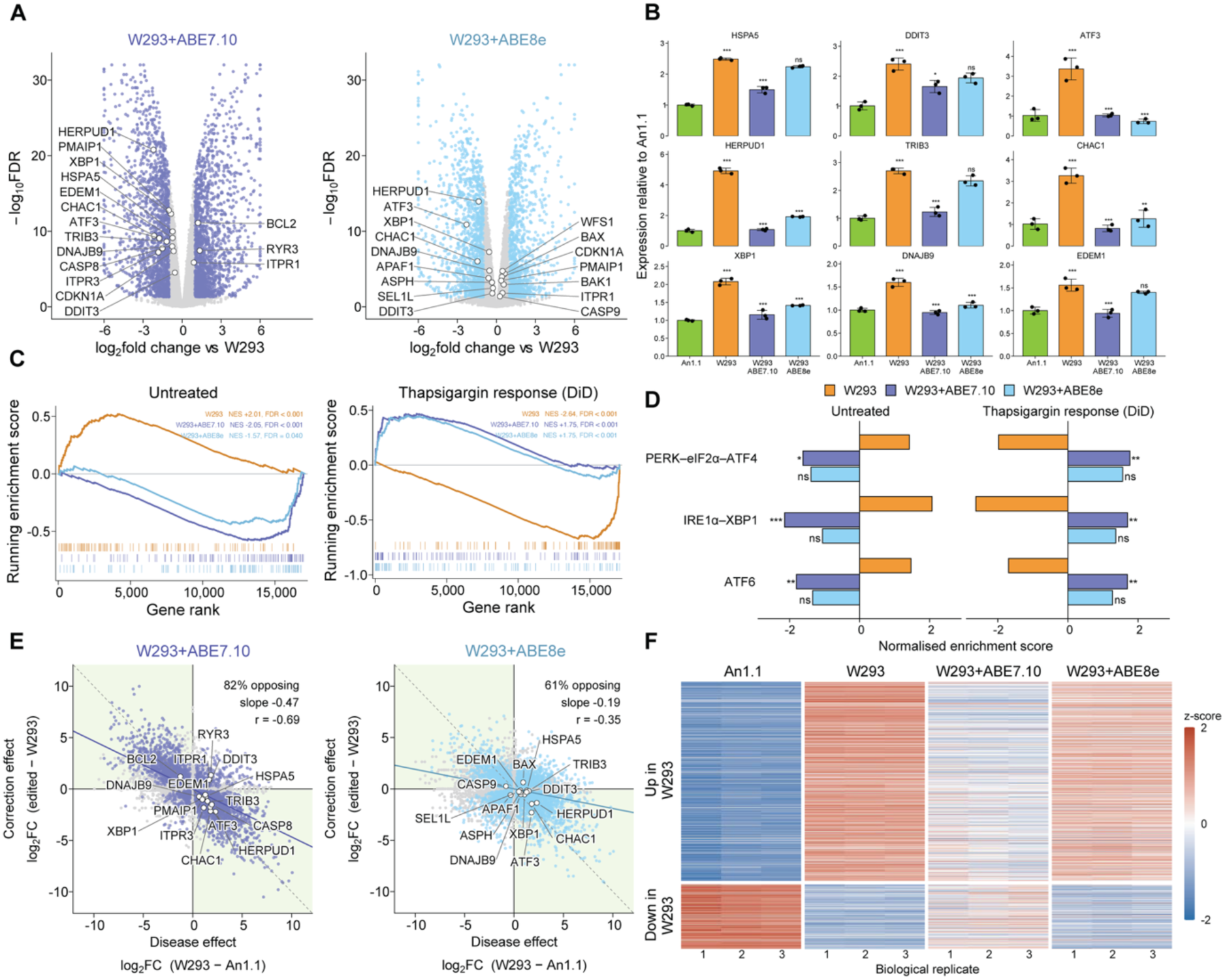
Transcriptomic effects of *WFS1* base editing in W293 NPCs. A, Volcano plots comparing bulk-edited W293+ABE7.10 and W293+ABE8e NPCs with untreated W293 NPCs at baseline. Each point is one of 20,644 genes retained across 40 RNA-sequencing libraries; colored points meet Benjamini–Hochberg false-discovery rate (FDR) < 0.05 and |log₂ fold change| > 1. Labeled genes were selected from prespecified unfolded protein response (UPR), apoptosis and endoplasmic reticulum calcium lists, irrespective of the direction of change. B, Expression of nine canonical UPR target genes in NPCs without thapsigargin or tunicamycin treatment (baseline), relative to the AN1.1 mean. Bars and whiskers show mean ± s.d.; points are independent culture-well libraries (n = 3 per group). One-way analysis of variance with Tukey-adjusted tests was performed on log₂ counts per million. Comparisons above W293 are against AN1.1; comparisons above each edited group are against W293. NS, adjusted *P* > 0.05; P ≤ 0.05, P ≤ 0.01 and **P ≤ 0.001. C, Preranked fgsea running-enrichment curves for HALLMARK_UNFOLDED_PROTEIN_RESPONSE at baseline (left) and for the thapsigargin response (right). The latter uses a difference-in-differences contrast: the change induced by thapsigargin within each cell group is compared with the change in the reference group, separating the stress response from baseline expression. Vertical ticks mark gene-set members; normalized enrichment scores (NES) and FDR values are indicated. The enrichment analysis used 10,000 permutations. D, NES for three published Reactome UPR-arm pathways, REACTOME_PERK_REGULATES_GENE_EXPRESSION (31 genes detected), REACTOME_IRE1ALPHA_ACTIVATES_CHAPERONES (50) and REACTOME_ATF6_ATF6_ALPHA_ACTIVATES_CHAPERONES (12), at baseline and for the thapsigargin difference-in-differences response. Orange bars show the W293-versus-AN1.1 contrast and colored bars the corresponding editor-versus-W293 contrasts. Bars on opposite sides of zero indicate opposing pathway directions; symbols show fgsea FDR for the indicated contrasts. The three arms were tested separately. E, Baseline rescue geometry for ABE7.10 (left) and ABE8e (right). For each gene, the horizontal coordinate is the disease effect, log₂ fold change in W293 versus AN1.1, and the vertical coordinate is the correction effect, log₂ fold change in the edited population versus W293. Opposite signs place a gene in a shaded (light green) quadrant and indicate movement toward healthy control (AN1.1); the dashed y = −x line denotes complete reversal. The solid line is the correction effect fitted through the origin. Among 13,829 genes differing between W293 and AN1.1 (FDR < 0.05 and |log₂ fold change| ≥ 0.25), correction opposed the disease direction for 82.3% of genes with ABE7.10 (slope −0.47) and 60.7% with ABE8e (slope −0.19). AN1.1 is non-isogenic and therefore defines a reference direction, not an isogenic rescue endpoint. F, Expression heatmap of 716 reliably detected genes that differ between untreated W293 and AN1.1 (FDR < 0.05, |log₂ fold change| > 1 and mean normalized count ≥ 50; 541 higher and 175 lower in W293). Rows are z-scored across the 12 untreated libraries and grouped by disease-effect direction; columns show three independent culture-well libraries per condition. The edited profiles show different degrees of movement toward the AN1.1 reference. Differential expression used robust edgeR quasi-likelihood models with cell-group-by-treatment and sequencing-order terms. Seven untreated W293 culture-well libraries across two sequencing orders anchored the order effect; B and F show three libraries per group from the first order. Preranked enrichment used signed square-root quasi-likelihood F statistics, as described in Methods. In D, NS, FDR ≥ 0.05; *FDR < 0.05; **FDR < 0.01; ***FDR < 0.001.

To assess the basal unfolded protein response (UPR) more broadly, we examined nine canonical UPR transcripts (Figure 3B). All nine were elevated in untreated W293 relative to AN1.1, ranging from approximately 1.6 times the AN1.1 mean for *EDEM1* to 4.9 times for *HERPUD1*. ABE7.10 significantly reduced all nine (adjusted *P* < 0.05), bringing *HERPUD1* and *ATF3* close to control AN1.1 levels, while *HSPA5* and *DDIT3* remained at approximately 1.5 and 1.7 times the AN1.1 mean, respectively. In contrast, ABE8e significantly reduced five of the nine transcripts. The reduction in basal UPR-associated expression was also evident at the pathway level. The Hallmark UPR gene set was positively enriched in untreated W293 relative to AN1.1 (normalized enrichment score [NES], 2.01; false discovery rate [FDR] < 0.001), whereas the edited-versus-untreated comparisons showed negative enrichment after both ABE7.10 (NES, −2.05; FDR < 0.001) and ABE8e (NES, −1.57; FDR = 0.040) (Figure 3C, left).

Given the elevated basal UPR activity in untreated W293 cells, we asked how these cells responded to an acute ER stress challenge and whether editing altered that response. We compared the thapsigargin-induced change in gene expression from each group’s own baseline. In this difference-in-differences analysis, the Hallmark UPR gene set showed a weaker transcriptional response in untreated W293 than in AN1.1 (NES, −2.64; FDR < 0.001), and both edited groups showed a stronger response than untreated W293 (NES, approximately 1.75 for each; FDR < 0.001) (Figure 3C, right). The weaker response in untreated W293 extended across gene sets representing all three arms of the canonical UPR: PERK–eIF2α–ATF4, IRE1α–XBP1 and ATF6. Relative to untreated W293, ABE7.10-edited cells showed significantly lower basal expression and a stronger response to thapsigargin across all three arms, while ABE8e shifted the same programs in the same directions without meeting the FDR significance threshold (Figure 3D). We also profiled the response to tunicamycin, which is chemically distinct from thapsigargin in that it induces ER stress by inhibiting N-linked glycosylation rather than by depleting ER calcium stores. Although enrichment patterns varied between stressors, editing generally opposed the differences between untreated W293 and AN1.1. This pattern was evident in both pathway-level GSEA scores and leading-edge analysis of the genes driving enrichment (Figure S5B–D). These findings are consistent with correction lowering chronically elevated basal UPR activity and restoring the adaptive capacity to respond to an additional ER stress challenge.

### ABE7.10 produces a broader shift toward the healthy transcriptional reference

We next asked whether transcriptional changes extended beyond UPR-associated pathways. Among 13,829 genes differing between untreated W293 and AN1.1 (FDR < 0.05; |log₂ fold change| ≥ 0.25), the estimated editing effect opposed the W293-versus-AN1.1 difference for 82.3% of genes after ABE7.10 and 60.7% after ABE8e, with corresponding fitted slopes of −0.47 and −0.19 (Figure 3E). These percentages describe the direction of estimated changes, irrespective of individual-gene significance. In an unbiased heatmap of 716 genes selected from the same baseline comparison, the ABE7.10 profile more closely resembled AN1.1, the non-isogenic healthy reference, than did the ABE8e profile (Figure 3F). Genome-wide comparisons of stress-induced transcriptional changes showed similar opposing effects after thapsigargin and tunicamycin treatment (Figure S5A). Together with the UPR analysis, these findings show that correction lowered basal UPR-associated expression, strengthened transcriptional responses to acute ER stress, and shifted global transcriptomic patterns toward the healthy AN1.1 reference, with more extensive rescue with ABE7.10 than ABE8e.

### ABE7.10 improves survival and mitochondrial readouts in differentiated patient neurons

To determine whether the rescue phenotypes observed in progenitor cells were also present in mature neurons, we differentiated ABE7.10-edited W292 and W293 iPSCs into iNeurons and assayed them on days 28–32. Representative images of the differentiated cultures, and of a culture under calcium recording, are shown separately (Figure S4B,C). Untreated neurons from both donors showed higher caspase-3/7 activity, a lower live-to-dead ratio and a lower TMRE mitochondrial membrane-potential signal compared with the healthy AN1.1 control, despite the absence of clinical Wolfram manifestations at the time of donor cell collection. Base editing improved all three parameters, reducing caspase activity, increasing the live-to-dead ratio and raising the TMRE mitochondrial membrane-potential signal in both patient lines (Figure 4A–C). Intracellular ROS also decreased significantly in both lines, with a larger reduction in W293 (Figure 4D). Total cellular NAD remained lower than the healthy reference and did not change significantly after correction (Figure 4E), whereas the cellular glutathione signal increased in both lines (Figure 4F). Together, these results show that ABE7.10-mediated correction improves survival and mitochondrial membrane potential in differentiated neurons, extending the functional benefits observed in NPCs.

**Figure 4.**
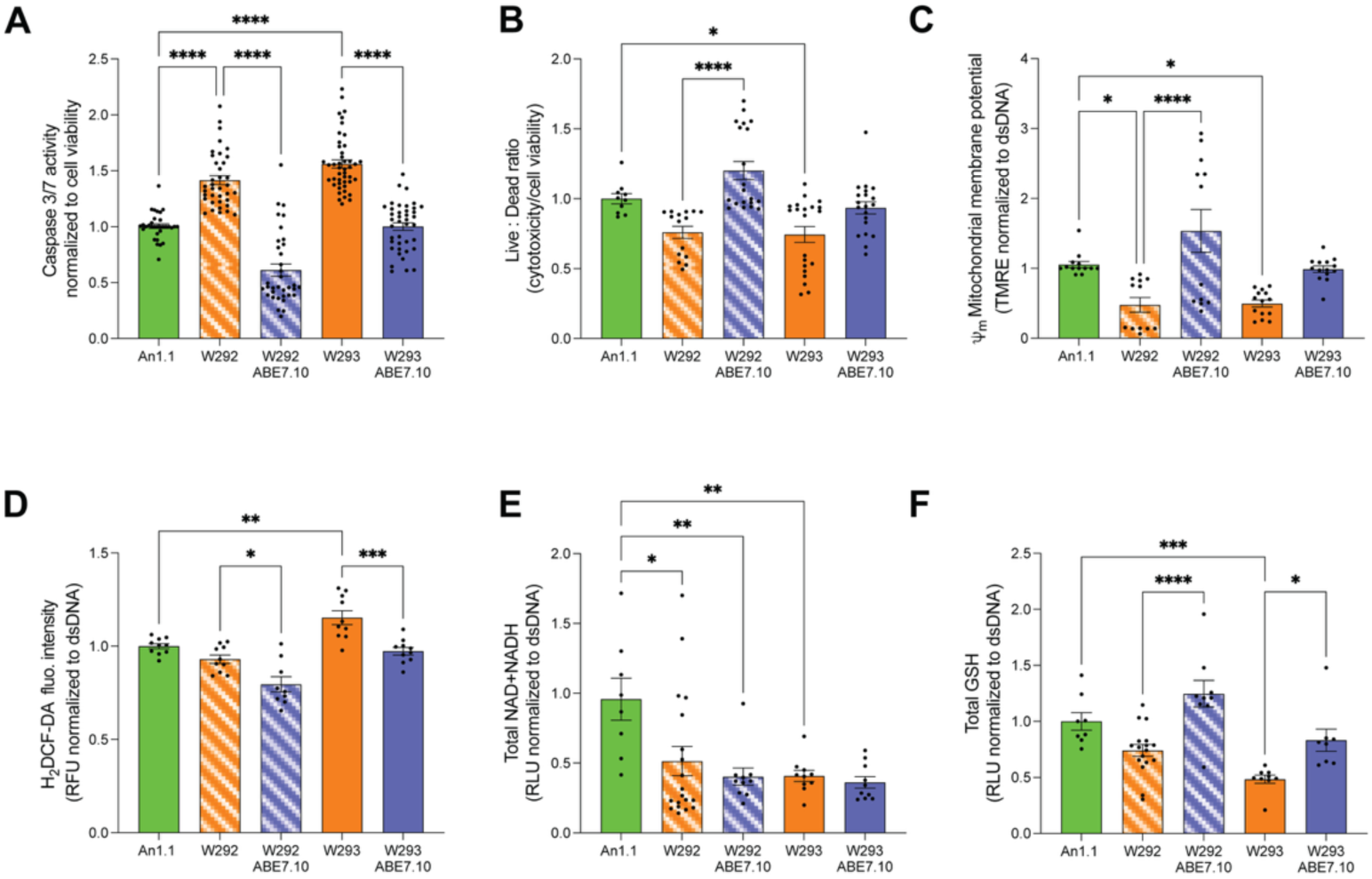
Functional responses in patient-derived excitatory cortical neurons (iNeurons). A,B, Caspase-3/7 activity normalized to matched viability fluorescence (A) and live-to-dead ratio calculated from viability and cytotoxicity signals in the same well (B). The W292 and W293 patient lines and their bulk ABE7.10-edited populations are shown. Two independent iNeuron differentiations contributed 6–12 independently grown cultures per plotted group in each differentiation. C, Plate-based mitochondrial membrane-potential dye (TMRE) fluorescence normalized to dsDNA measured from the same assay well after fluorescence acquisition. Two independent iNeuron differentiations contributed 4–6 independently grown cultures per plotted group in each differentiation. D–F, Intracellular H₂DCFDA fluorescence (D), total cellular NAD (NAD⁺ + NADH; E) and cellular glutathione (F), normalized to dsDNA and expressed relative to AN1.1 as indicated. Two independent iNeuron differentiations contributed 3-6 independently grown cultures per plotted group in each differentiation. Assays were performed in day-28–32 iNeurons differentiated without astrocyte coculture to localize and contain the disease effects in neurons. Points show the observations plotted for each condition. Data are mean ± s.e.m. where shown. For the GraphPad Prism comparisons shown, NS, *P* > 0.05; *P ≤ 0.05; **P ≤ 0.01; ***P ≤ 0.001; ****P ≤ 0.0001.

### A single eVLP treatment corrects p.Arg558Cys in SC-islets from donors with diabetes

We next tested W261 and W273, whose donors had developed diabetes, in SC-islets. As a feasibility check before committing editor-loaded particles to these cultures, we first treated stage-6 islet cells with eVLPs packaging a GFP reporter protein for 6 h. This labeled approximately 50% of viable singlets (Figure S4E), setting the practical ceiling on the editing efficiency attainable in the SC-islet assays that follow. The editing cultures then received a single 6-h eVLP treatment on stage-6 day 7, when the cells are close to being terminally differentiated and committed to an endocrine cell fate, recapitulating the clinical progression when patients have developed diabetes mellitus. SC-islet clusters were recovered for 7 days before functional assessment (Figure 5A). Representative endocrine identity after the six-stage protocol was confirmed by NKX6.1 and C-peptide co-expression in the healthy control and in patient-derived lines (Figure S4F–H). Notably, representative images of stage-6 day-15 SC-islet cells treated with either ABE7.10 or ABE8e showed morphology more similar to healthy control AN1.1 clusters than to untreated patient lines (Figure 5A and S4D).

**Figure 5.**
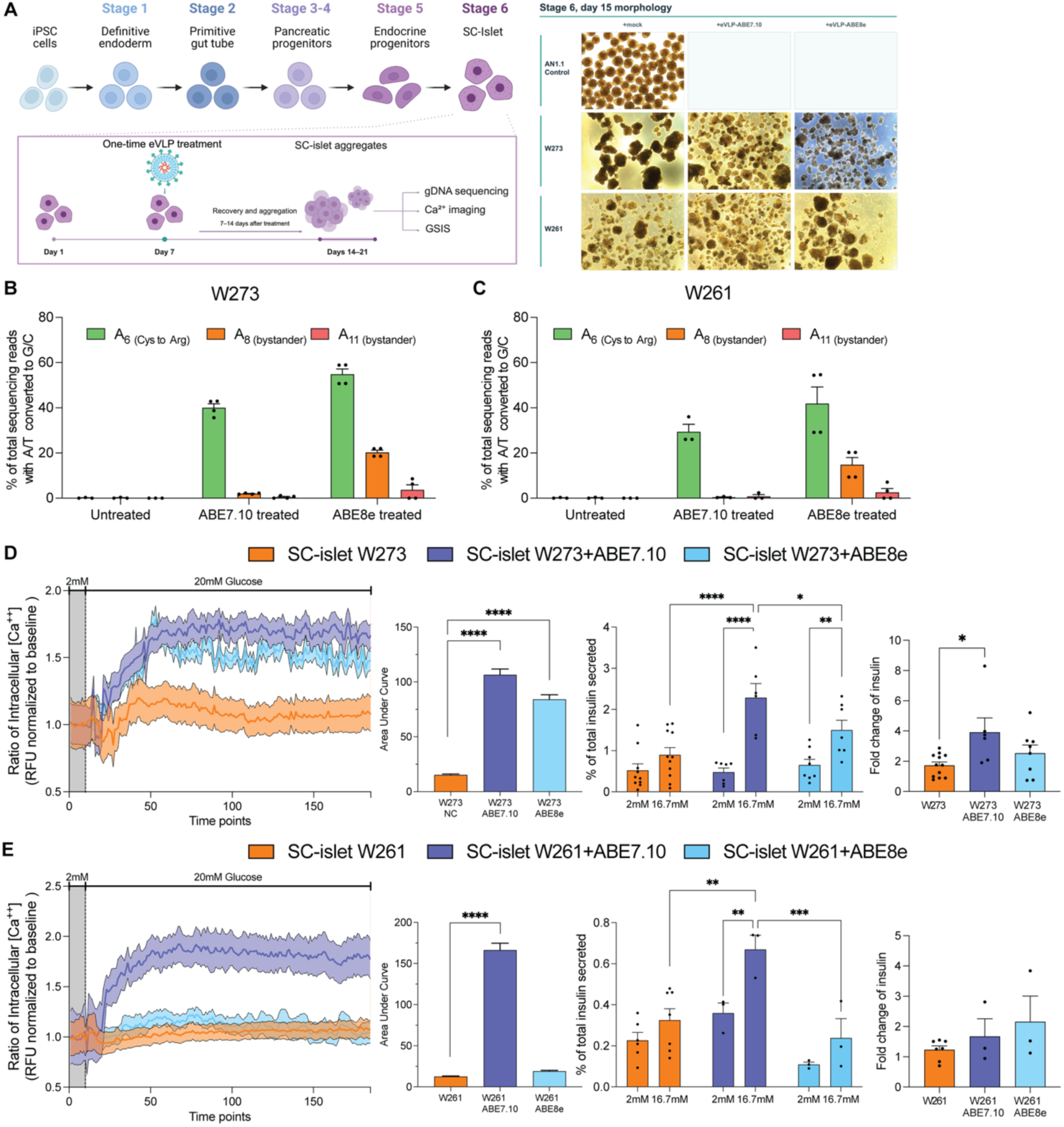
Base editing and functional responses in stem cell-derived islets. A, Schematic of iPSC-to-SC-islet differentiation under the six-stage islet differentiation protocol with one eVLP treatment on stage-6 day 7, alongside representative stage-6 day-15 morphology of AN1.1, W273 and W261 cultures under the displayed mock and editor-treatment conditions. Scale bar, 100 μm. B,C, Target-site correction and bystander conversion in bulk W273 (B) and W261 (C) SC-islets after ABE7.10 or ABE8e eVLP treatment. (n=4 biological replicates submitted for sequencing run that generated the data points in the figure) D,E, Functional measurements in W273 (D) and W261 (E) SC-islets. Each row shows Calbryte 520 AM calcium traces under confocal microscopy during perifusion from 2 mM basal to 20 mM stimulated glucose, islet-level area under the curve (AUC), static insulin secretion at 2 mM and 16.7 mM glucose, and the corresponding stimulation fold change. Approximately 30 cellular regions of interest were averaged into one islet trace; these regions are subsamples, and each islet is one biological replicate for AUC. AUC spans the full recording after subtraction of the prestimulation baseline for each trace. Each insulin-secretion preparation comprised approximately 15–30 islet clusters and was expressed as a percentage of total insulin content obtained from acid-ethanol digestion. Experiments included two independent differentiations per patient line and at least three biological islet preparations. Technical duplicate wells were measured where applicable. Calcium traces show mean ± s.e.m. where indicated. For the GraphPad Prism comparisons shown, NS, *P* > 0.05; *P ≤ 0.05; **P ≤ 0.01; ***P ≤ 0.001; ****P ≤ 0.0001.

In bulk W273 islets, ABE7.10 corrected approximately 40% of target alleles with approximately 2% A_8_ bystander conversion; ABE8e corrected approximately 55% with approximately 20% A_8_ conversion (Figure 5B). The corresponding W261 values were approximately 29% and near-zero A_8_ conversion with ABE7.10, versus 42% and 15% with ABE8e (Figure 5C). These fractions describe mixed SC-islet preparations, in which insulin-producing β cells predominate, and do not identify the edited endocrine cell type.

### ABE7.10 improves glucose-evoked calcium and insulin responses in SC-islets

Untreated W273 and W261 islets had small cytosolic calcium responses when glucose was raised from 2 mM to 20 mM during perifusion of Calbryte 520 AM-loaded clusters. After ABE7.10 editing, the integrated calcium response, measured as the area under the curve across the full recording (normalized to the pre-stimulus baseline), increased approximately 6-fold in W273 and more than 10-fold in W261, and the rise was sustained for the remainder of the recording in both lines (Figure 5D,E). ABE8e also increased the W273 calcium response, whereas its effect was much smaller in W261. These traces indicate improved glucose sensing and responsiveness after correction.

At basal glucose, insulin secretion was similar before and after ABE7.10 in W273 and increased after editing in W261 (Figure 5D,E). At 16.7 mM glucose, ABE7.10-treated islets from both lines secreted more insulin than at 2 mM. In W273, high-glucose secretion and the stimulation index also increased significantly relative to untreated islets, with the index rising from 1.7 to 3.9. W261 islets treated with ABE7.10 also showed a within-group rise in insulin secretion at high glucose, but their stimulation index was not significantly different from untreated W261 islets. ABE8e showed a glucose-dependent insulin increase within W273; its functional results were less consistent across the two donor lines. Together, these findings show improved glucose responses after stage-6 editing in islets derived from donors with documented diabetes, and suggest that ABE7.10 is more effective and consistent at restoring glucose-stimulated insulin secretion.

### ABE7.10 shows lower observed editing at nominated candidate off-target sites

We nominated candidate off-target loci using three sequence-based tools, which returned 36 predictions from GuideScan2^32^, 100 from the Integrated DNA Technologies design checker and 958 from CRISPRseek^33^. We merged the predicted loci by genomic coordinates and prioritized them by guide similarity and genomic context for targeted sequencing (Figure 6A–C). The 51 selected Tier 1 candidates comprised 15 coding-exon, 23 genic noncoding and 13 intergenic sites (Figure 6D). Of these 51 loci, 47 passed amplification and coverage criteria and were quantified in iPSCs and NPCs after editing with ABE7.10 or ABE8e. Genomic coordinates, gene assignments and the locus-specific first-round amplicon primers for every nominated candidate are listed in Table S1A, and the dual-index primers used for library construction in Table S1B.

**Figure 6.**
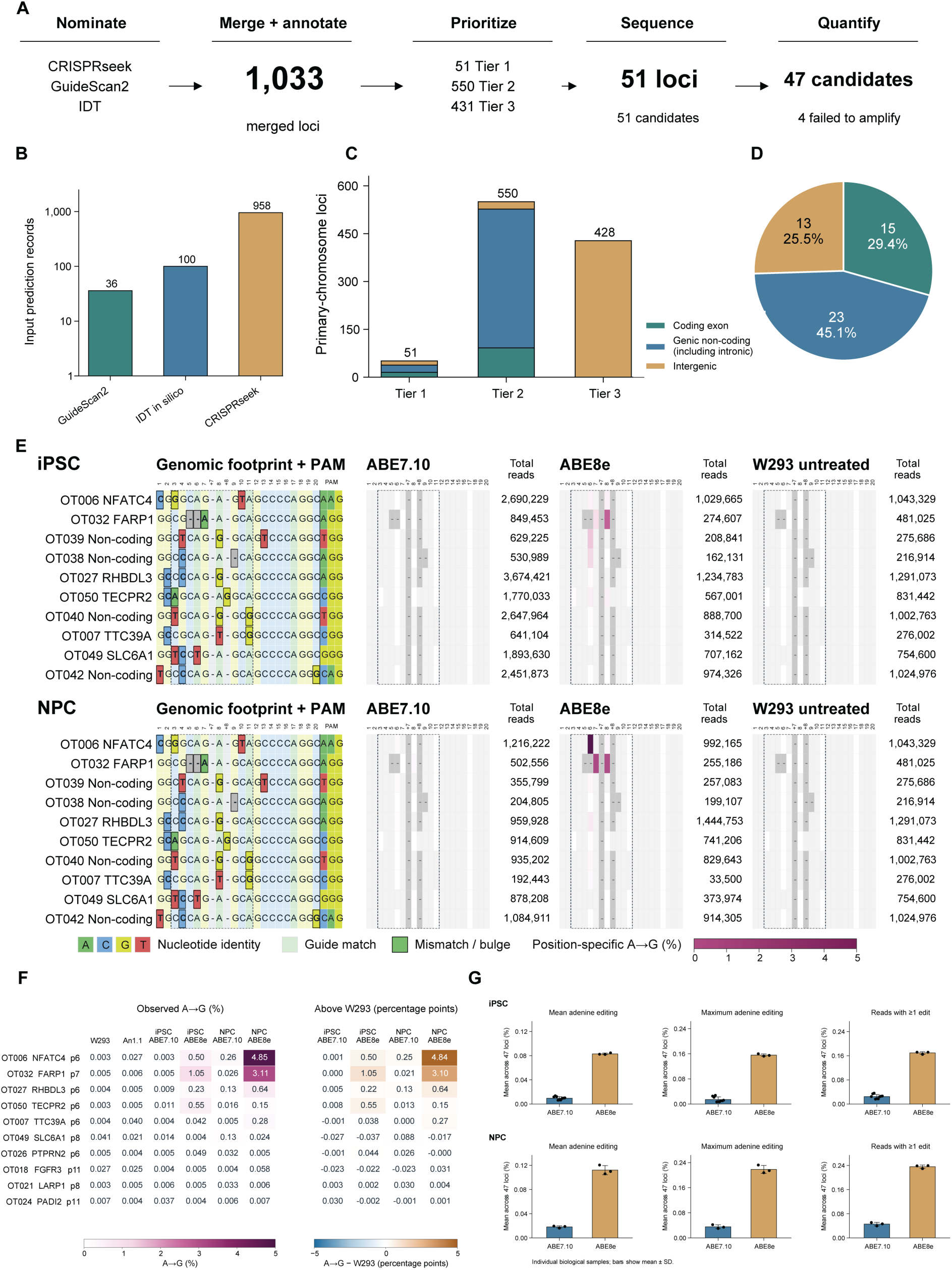
Targeted assessment of nominated off-target loci. A, Computational nomination, coordinate merging, prioritization and targeted sequencing of candidate off-target loci. Of 51 selected candidates, 47 passed amplification and coverage criteria and were quantified. B, Numbers of input predictions from GuideScan2 (36), the IDT design checker (100) and CRISPRseek (958). C,D, Priority-tier composition of primary-chromosome loci (C) and genomic annotations of the 51 selected Tier 1 candidates (D: 15 coding-exon, 23 genic noncoding and 13 intergenic). E, Guide-position-specific A→G or complementary T→C conversion at the strongest observed candidate sites in edited iPSCs (top) and NPCs (bottom), alongside the displayed untreated references. The heatmaps show guide sequence, position and protospacer-adjacent motif context; condition-specific replicate counts are printed in the panel. For iPSC, ABE7.10 sample contains 9 biological replicates, n=3 for the rest of iPSC and NPC samples. F, Observed conversion at selected protein-coding exonic loci only, with the same adenine compared across iPSC and NPC conditions. Colors indicate absolute conversion and the difference from the W293 untreated reference, respectively. G, Across the 47 quantified off-target loci, mean adenine editing, the maximum group-mean editing at one adenine (Aₘₐₓ) and the fraction of callable reads with at least one conversion, stratified by cell type and editor. Genomic coordinates, gene assignments, priority tier and the locus-specific first-round amplicon primers for all nominated candidates are listed in Table S1A; the dual-index primers used for library construction are listed in Table S1B. Position-specific conversion is converted-base calls divided by callable A/C/G/T calls with Phred quality ≥ 30; guide-aligned positions 3–11 are the primary window. Four candidates (OT012, OT029, OT046 and OT047) were excluded for inadequate amplification or coverage.

Consistent with the higher deamination rate reported for ABE8e^30^, mean adenine conversion across the 47 evaluated loci was higher with ABE8e than with ABE7.10 in both iPSCs (approximately 0.082% versus 0.0095%) and NPCs (approximately 0.113% versus 0.018%). The maximum group-mean conversion at a single adenine and the fraction of reads with any conversion showed the same ordering (Figure 6G). The highest conversion was observed at OT006, a coding-exon site in *NFATC4*, where NPC conversion reached approximately 4.8% with ABE8e and remained below 0.3% with ABE7.10 (Figure 6E). Higher conversion with ABE8e was also evident across the protein-coding exon subset, where an off-target conversion is most likely to carry a functional consequence (Figure 6F). Locus-level means for all 47 retained candidates, their reverse cumulative distribution across editors and cell types, and per-locus values with individual biological samples are shown separately (Figure S6A–C). The functional improvements observed with ABE7.10 in patient-derived cells, together with its lower off-target editing relative to ABE8e, support advancing ABE7.10 to *in vivo* studies to assess its potential for clinical development.

## Discussion

We show that a single transient treatment with engineered virus-like particles carrying an adenine base editor ribonucleoprotein corrects the recurrent Ashkenazi Jewish *WFS1* c.1672C>T (p.Arg558Cys) founder allele in unselected patient-derived cells, and improves function in the lineages most affected in Wolfram syndrome. In homozygous neural progenitor cell (NPC) cultures, on-target conversion reached approximately 85% with ABE7.10 and 95% with ABE8e without clonal selection or enrichment. Edited NPCs showed reduced susceptibility to apoptosis, improved mitochondrial function, redox balance and ER calcium handling, and lower basal expression of unfolded protein response (UPR) genes, consistent with reduced ER stress^7,8^. Comparisons of eVLP-treated and untreated cultures within each patient line controlled for donor genetic background. Several cellular and transcriptional readouts also shifted toward those of AN1.1, the non-isogenic healthy reference, and improvements in survival and mitochondrial function were reproduced in two additional donor lines, supporting consistency across patient backgrounds. In stem cell-derived islets, editing at the end of differentiation improved glucose-evoked calcium responses and insulin secretion.

ABE7.10 produced greater functional recovery on several measures despite lower on-target conversion. ABE8e efficiently converted the bystander adenines at protospacer positions A_8_ and A_11_, consistent with its wider editing window^30^. Mean off-target editing across the 47 assayed loci was also lower with ABE7.10 in both iPSCs and NPCs. These differences accompanied more complete functional and transcriptional recovery after ABE7.10 editing. In NPCs, mitochondrial respiration approached healthy reference levels after ABE7.10 treatment and remained intermediate after ABE8e treatment. Among genes differing at baseline between untreated W293 and AN1.1, estimated editing effects opposed that difference for 82.3% of genes after ABE7.10 and 60.7% after ABE8e. ABE7.10 also reduced all nine assayed basal UPR transcripts. Structure-based prediction indicates that the A_11_ substitution, p.Leu556Pro, was more destabilizing whereas p.Leu557Pro fell within the uncertainty of the algorithm (Figure S8). More frequent A_11_ editing could therefore contribute to the weaker functional recovery observed with ABE8e. Thus, higher on-target conversion did not translate into greater functional recovery, underscoring the importance of editing precision and functional outcomes rather than on-target efficiency alone. Taken together, the greater functional rescue, fewer bystander substitutions and lower observed off-target editing support prioritizing ABE7.10 for further preclinical evaluation.

Prior studies showed that several Wolfram syndrome phenotypes respond to pharmacological or genetic intervention. Dantrolene reduced cell death in patient-derived NPCs^34^, although an open-label trial detected no significant improvement in residual β-cell function^35^. The chemical chaperones 4-phenylbutyrate and tauroursodeoxycholic acid (4-PBA/TUDCA) increased insulin secretion in stem cell-derived islets from patients carrying p.Arg558Cys^12^, and early clinical studies of ER proteostasis modulators have reported encouraging findings^13^. Studies using clonally corrected iPSCs in pancreatic models and wolframin supplementation in neural models further established that restoring wolframin can improve cellular function^3,26,27^. We build on these findings by correcting the endogenous allele through transient ribonucleoprotein delivery and demonstrating functional rescue in bulk, unselected patient-derived cultures. To our knowledge, this is the first study to integrate neural and pancreatic patient-derived models within a single experimental framework and demonstrate rescue of disease-associated phenotypes in both lineages following a single eVLP treatment.

Because the donor lines available to us differed in clinical presentation at collection, we assessed functional rescue in models derived from donors with different clinical histories. The neural lines came from sibling donors aged 6 and 9 years with no recorded Wolfram manifestations at collection, yet we found that those cells already carried the cellular phenotype, including elevated apoptotic vulnerability, reduced mitochondrial activity, oxidative imbalance, diminished releasable ER calcium and constitutively raised unfolded protein response activity. Correction improved these NPC phenotypes, and benefits in survival and mitochondrial membrane potential extended to differentiated excitatory cortical neurons. NPCs from an adult donor with established diabetes and optic atrophy carried similar abnormalities and responded in the same direction, so the neural benefit is not confined to cells taken before clinical symptoms manifest. Similarly, in the pancreatic lineage, stem cell-derived islets were generated from donors whose diabetes had been diagnosed at 20 and 54 years of age, and correction at the end of differentiation improved glucose-evoked calcium responses and static insulin secretion. In our registry cohort, the median recorded age at diabetes onset was 24 years and at optic atrophy 29.5 years, compared with 5.35 and 12 years among participants with other biallelic *WFS1* variants (Figure 1B), consistent with earlier reports of a comparatively mild course in individuals carrying this founder allele^16^. Cells from donors with no recorded manifestations nonetheless carried the phenotype, suggesting that disease-associated cellular dysfunction can be detected in models derived from individuals before clinical onset^36^. These findings support evaluating genetic correction both before and after clinical onset. Rescue in reprogrammed cell models from symptomatic donors does not establish reversal of established organ damage in patients.

The recurrence of p.Arg558Cys in the Ashkenazi Jewish population creates an opportunity to develop a single guide–editor combination for a genetically defined patient population. With a reported carrier frequency of approximately 1 in 43^16^ and relatively late clinical onset, this founder variant offers an opportunity to integrate genetic screening with allele-specific therapy. Carrier-screening programs for founder disorders such as Tay-Sachs disease are well established in Ashkenazi Jewish communities^37^, providing infrastructure that could support community-engaged screening, genetic counseling and family-based cascade testing. Beyond reproductive risk assessment, such screening could identify presymptomatic individuals and patients with previously unrecognized disease, including those misdiagnosed with type 2 diabetes. Early molecular diagnosis could enable clinical surveillance and evaluation of intervention before irreversible organ damage.

Genetic screening could also provide a foundation for developing and validating companion diagnostics to confirm the target genotype and identify individuals eligible for allele-specific gene-editing therapy. The same editing reagent could also potentially benefit compound heterozygotes carrying one allele of p.Arg558Cys, provided editing outcomes, specificity and functional rescue are established in this genetic context. A shared reagent could streamline therapeutic development by consolidating manufacturing and preclinical safety assessment across a genetically defined patient population. More broadly, the coordinated development of population-based genetic screening, companion diagnostics and allele-specific therapeutics may provide a scalable model for precision medicine in inherited disorders associated with recurrent pathogenic variants.

Clinical translation of these findings will require effective delivery to disease-relevant neural and pancreatic cell types. eVLP-mediated RNP delivery is designed to provide transient editor activity without introducing an editor-encoding transgene. The next step is to determine whether a single administration can achieve sufficient *in vivo* correction in disease-relevant neural and pancreatic cell types. Potential routes for evaluating local delivery include intraductal administration for the pancreas and intrathecal or intracerebroventricular administration for the central nervous system. If eVLP delivery proves insufficient, dual-AAV delivery of a split base editor could be evaluated as an alternative^38–40^. Further preclinical work will require dose optimization, assessment of the durability of correction and functional benefit, and characterization of immune responses and off-target editing. Together, our findings establish the feasibility of transient, allele-specific correction of p.Arg558Cys and demonstrate functional rescue of disease-associated dysfunction across unselected patient-derived neural and pancreatic models, providing the foundation for the further development of an allele-specific therapy for Wolfram syndrome within an integrated framework of early genetic diagnosis and targeted intervention.

### Limitations of the study

This study establishes that a deliverable correction restores cellular function in patient-derived human models of both affected lineages, but it does not establish *in vivo* delivery, long-term durability, or safety in a whole organism. Because all delivery in this study was to cultured cells, the efficiency, tropism and safety of eVLP-mediated delivery to pancreatic and neural tissue *in vivo* are not addressed here. The editing frequencies we report should not be read as predictive of frequencies achievable in a patient. For the same reason, durability and immunogenicity remain untested, since cells received one exposure and were assayed over days to weeks, with no long-term follow-up, no redosing data, and no assessment of immune responses to the particle or to the editor protein.

Several features of the model system further bound what can be concluded from these data. The healthy comparator line AN1.1 is not isogenic to the patient lines, so differences between untreated patient cells and AN1.1 reflect genetic background in addition to *WFS1* genotype. We therefore interpret that contrast as establishing the direction of the disease signature rather than an absolute normal, and rely on the isogenic within-line comparison of untreated and editor-treated cultures for the effect attributable to correction. The availability and behavior of patient lines also constrained the design, since not all patient-derived iPSC lines differentiate reliably, or with comparable efficiency, into every lineage. Line allocation therefore followed differentiation performance rather than a designed comparison, and the two lineages were assayed in different donors. The transcriptomic analysis was performed in one line and is supported in the others by functional assays, so the study is not powered to compare rescue between lineages or across donor ages. The structural consequences of the bystander substitutions were estimated computationally on an isolated fragment of wolframin modeled without its membrane environment, so they indicate a likely difference in structural cost between the two substitutions rather than a measured effect on wolframin function or abundance. Finally, the models used here are immature relative to adult human tissue, and stem cell-derived islets and induced neurons do not fully recapitulate adult β-cell or cortical neuronal physiology^41–43^, with the neural readouts weighted toward progenitors. The retina is not directly represented, since patient-derived models of retinal ganglion cells and visual cortex remain limited and retinal ganglion cells degenerate without maintained projection to their central targets^44^, and we are developing brain organoid platforms to model the central nervous system phenotype of Wolfram syndrome more faithfully^45^.

## Methods

### EXPERIMENTAL MODEL AND STUDY PARTICIPANT DETAILS

#### Human participants and patient-derived cell lines

Patient-derived induced pluripotent stem cells (iPSCs) were reprogrammed from peripheral blood mononuclear cells collected through the Washington University Wolfram Syndrome Research Clinic in St. Louis. Derivation of iPSC lines and all use of participant-derived material were conducted under protocols approved by the Washington University in St. Louis Institutional Review Board, with written informed consent from every participant and with parental permission and participant assent where the participant was a minor at enrollment.

All patient lines used in this study are homozygous for *WFS1* c.1672C>T (p.Arg558Cys), described against RefSeq transcript NM_006005.3. AN1.1 is a non-isogenic control line derived in house at Washington University in St. Louis from an unrelated healthy donor. Neural progenitor studies used W292, W293 and W275; iNeuron studies used W292 and W293; stem cell-derived islet studies used W261 and W273, with additional differentiation optimization in W292, W293 and W367. W292 and W293 were derived from sibling donors. Donor age at collection, sex and recorded clinical status are given in Table 1.

#### iPSC derivation

Reprogramming was performed by the Genome Engineering and Stem Cell Center at Washington University in St. Louis. Peripheral blood mononuclear cells were isolated from whole blood and reprogrammed by Sendai virus delivery of the reprogramming factors using the CytoTune-iPS Sendai Reprogramming Kit (Thermo Fisher Scientific), an integration-free method that leaves no reprogramming transgene in the host genome. Emerging colonies were picked manually and expanded clonally, and the core released lines that passed its standard quality control. The *WFS1* genotype of each released line was confirmed by sequencing of the c.1672C>T locus.

#### Clinical record ascertainment and chart review

Clinical data were drawn from the Washington University Wolfram Syndrome International Registry and Clinical Study, which enrolls individuals with a molecularly confirmed *WFS1* diagnosis. All registry activity, including record abstraction and review of the electronic medical record, was performed under Institutional Review Board approval at Washington University in St. Louis and in accordance with the Health Insurance Portability and Accountability Act. Participants provided written informed consent, with parental permission and assent where applicable. Records were de-identified under a coded study identifier before analysis, and no protected health information is reported.

Participants were partitioned by *WFS1* genotype, using the clinical molecular report on file, into homozygotes for p.Arg558Cys, heterozygotes carrying p.Arg558Cys in trans with a second *WFS1* variant, and participants carrying other biallelic *WFS1* variants. For each participant we extracted the recorded age at diagnosis of the four principal Wolfram manifestations to be included in the main figure: diabetes mellitus, optic atrophy, arginine vasopressin deficiency (previously termed central diabetes insipidus), and sensorineural hearing loss. A participant entered the analysis only with an unambiguous biallelic genotype, and a manifestation contributed an age only where that age was documented or the manifestation was explicitly recorded as absent. Ages that were unknown, ambiguous, unrecorded or chronologically inconsistent were excluded.

Registry responses are captured in REDCap, and chart review was performed by a qualified clinical research coordinator using both the REDCap record and the institutional electronic medical record. Each participant’s registry entry was cross-referenced against clinical documentation where records were available, including clinic notes, laboratory results, ophthalmology and audiology evaluations, imaging reports and outside records scanned into the chart. Where a registry entry and the clinical documentation disagreed, the primary source documentation was taken as correct. Discrepancies between participant-reported and documented ages were rare.

#### Cell culture

iPSCs were maintained in mTeSR Plus (STEMCELL Technologies, 100-0276) on Matrigel-coated (Corning, 354277) tissue-culture-treated plates and passaged with ReLeSR (STEMCELL Technologies, 100-0484). Neural progenitor cells were cultured in STEMdiff Neural Progenitor Medium (STEMCELL Technologies, 05833) on Matrigel and passaged with Accutase (STEMCELL Technologies, 07920), with 5 μM Y-27632 dihydrochloride (STEMCELL Technologies, 72304) added if cell recovery or growth had been impaired at the previous passage. Gesicle Producer 293T cells (Takara, 632617) were grown in Dulbecco’s Modified Eagle’s Medium with GlutaMAX (Thermo Fisher Scientific) supplemented with 10% (v/v) fetal bovine serum. All cells were maintained at 37 °C in 5% carbon dioxide and were confirmed negative for mycoplasma.

### METHOD DETAILS

#### Molecular cloning

All sgRNA constructs were assembled using kinase-ligase-DpnI (KLD) cloning, Gibson assembly, or Golden Gate assembly. eVLP plasmids were generated by Gibson assembly of PCR-amplified inserts. rAAV vector plasmids were generated by restriction enzyme digestion followed by Gibson assembly of PCR-amplified inserts. DNA was amplified using either Phusion High-Fidelity DNA Polymerase (Thermo Fisher Scientific) or Q5 High-Fidelity DNA Polymerase (New England Biolabs). Plasmids used for mammalian tissue culture were propagated in 5-alpha or NEB Stable E. coli (New England Biolabs) and purified using the QIAprep Spin Miniprep Kit (Qiagen), ZymoPURE II Midiprep Kit (Zymo Research) or PureYield Plasmid Miniprep System (Promega).

#### ABE-eVLP production and purification

ABE-eVLPs were generated as described previously^28,29^, with all productions performed in T75 flasks (Celltreat). Gesicle Producer 293T cells were seeded at 5 × 105 cells per mL in 10 mL of DMEM containing 10% FBS per flask. After 20-24 h, cells were transfected with 9.3 μg total plasmid DNA using jetPRIME transfection reagent (Polyplus) according to the manufacturer’s instructions. For v4 ABE-eVLP production, plasmids encoding VSV-G, MMLVgag-pol, MMLVgag-3xNES-ABE, and the sgRNA were combined at a relative ratio of 1:8.4375:2.8125:11. Culture supernatants were collected 44-48 h after transfection and clarified by centrifugation at 1,000 x g at 4 °C for 5 min. Clarified supernatants were passed through a 0.45 μm polyvinylidene difluoride filter and centrifuged over a 20% (w/v) sucrose cushion in 25 mM Tris (pH 7.2) at 4,000 x g or greater for at least 20 h at 4 °C. Pellets were resuspended in cold 25 mM Tris (pH 7.2) supplemented with 10% sucrose and 0.05% Poloxamer. eVLPs were aliquoted and stored at -80 °C, thawed on ice immediately before use, and not subjected to repeated freeze-thaw cycles. eVLP particle count was quantified using a NanoFCM nanoparticle flow cytometry analyzer.

#### Guide RNA and editor screening

Two sgRNAs targeting the p.Arg558Cys region were selected for screening: guide 1 for SpCas9^46^ and guide 2 for SaCas9-KKH, which recognizes an NNNRRT protospacer-adjacent motif (PAM)^47,48^. Each guide was tested with its corresponding Cas9 scaffold fused to ABE7.10^18^, ABE8e^30^ or ABE9^49^, giving six guide-editor combinations. Patient-derived iPSCs were seeded on Matrigel in 24-well plates at approximately 60-70% confluence on day 0. On day 1, cells were transfected with 250 ng sgRNA-expression plasmid and 750 ng ABE-expression plasmid using 1.5 μL Lipofectamine Stem Transfection Reagent (Invitrogen, STEM00001) in 500 μL per well. Medium was replaced after 24 h, and imaging and sample collection were performed 48 h later, on day 4. Controls received either the sgRNA plasmid or the editor plasmid alone. Three independent transfection experiments were performed for each guide-editor combination. Guide 1 was selected for its higher and more consistent on-target correction and lower bystander editing.

#### Neural progenitor cell differentiation, eVLP treatment and bulk expansion

Neural progenitor cells were generated in house by aggregate formation and neural-rosette selection. Accutase-dissociated iPSCs were seeded in V-bottom 96-well plates at 4-6 × 10^4^ cells per well in 100 μL neural induction medium containing 10 μM Y-27632. Induction medium consisted of Neurobasal-A with B27 without vitamin A, GlutaMAX, non-essential amino acids, penicillin-streptomycin and beta-mercaptoethanol, supplemented with 100 nM LDN193189 and 10 μM SB431542. Half the medium was replaced on day 2. On day 4, aggregates were transferred to dishes coated with poly-L-ornithine (20 μg/mL) and laminin (10 μg/mL), with medium changes every other day until day 12. Rosettes were isolated using STEMdiff Neural Rosette Selection Reagent (STEMCELL Technologies, 05832) for approximately 50 min at 37 °C and replated on Matrigel and laminin. Cells were transitioned through a 1:1 mixture of induction medium and STEMdiff Neural Progenitor Medium before maintenance in Neural Progenitor Medium. Neural progenitor identity was assessed by SOX2 expression, and all experiments used passages 5-14, beyond which proliferative capacity declines.

For editing, neural progenitor cells were plated in Matrigel-coated 96-well plates at approximately 22-30% confluence on day 0. On day 1, each well received 10 μL of a 100-fold-concentrated eVLP preparation delivering guide 1 with SpCas9-ABE7.10 or SpCas9-ABE8e, in a final volume of approximately 200 μL containing 4 μg/mL polybrene (hexadimethrine bromide; Sigma-Aldrich, H9268). After 48 h, treatment medium was replaced with neural progenitor growth medium. Cells were expanded for approximately five passages before sequencing and functional assays, without enrichment, selection or single-cell cloning. iPSCs used for iNeuron generation received the same eVLP regimen and were expanded in mTeSR Plus. Untreated control cultures received mock-treatment medium prepared identically but without functional eVLPs.

#### Induced excitatory cortical neuron (iNeuron) differentiation

*NGN2* was introduced into iPSCs by lentiviral transduction^42^ shortly before differentiation using the doxycycline-inducible construct pLV-TetO-hNGN2-Puro (Addgene, 79049), and stable transduced cultures were established by selection in 4 μg/mL puromycin. eVLP-treated iPSCs were dissociated with Accutase and plated on Matrigel at approximately 2 × 10^5^ cells per well of a six-well plate in mTeSR Plus with ROCK inhibitor. The following day was designated day 0, when 4 μg/mL doxycycline was added. Cultures received mTeSR Plus with doxycycline through day 3, were transitioned to N2B27+ on day 4, and received N2B27+ containing doxycycline and 500 nM cytarabine on day 5. N2B27+ comprised Neurobasal and DMEM/F12 at a 1:2 ratio with 0.5x B27+, 1x N2, glutamine, non-essential amino acids, penicillin-streptomycin and beta-mercaptoethanol. On day 6, cells were dissociated with Accutase and replated at approximately 3 × 10^4^ cells per 96-well on poly-L-ornithine (0.1 mg per mL) followed by laminin (5 μg/mL). Cultures were maintained without astrocyte co-culture. Replacement medium contained cytarabine (0.5-1 μM) during early maturation and BDNF (10 ng per mL) from day 10. From day 14, half-volume changes of BrainPhys supplemented with SM1, BDNF and glucose were performed every other day. Functional assays were performed on days 28-32 in untreated and ABE7.10-treated patient cultures and healthy controls.

#### Stem cell-derived islet differentiation

Patient-derived W261 and W273 iPSCs were differentiated into stem cell-derived islets using the published six-stage protocol^41,50^, with line-specific latrunculin A concentrations. Single cells were seeded at 0.74 × 10^6^ cells per cm^2^ in mTeSR1 supplemented with Y-27632. After 24 h, differentiation was initiated with stage 1 medium at 0.33 mL per cm^2^. Latrunculin A was included during the first 24 h of stage 1 at 0.1 μM for W261 and 0.135 μM for W273.

Subsequent stages used the published stage-specific media and factors with daily medium changes. Additional differentiation optimization used 0.175 μM latrunculin A for W292, W293 and 0.05 or 0.1 μM for W367. Medium was replaced every other day after reaggregation, and clusters were harvested on stage 6, days 14 to 21 for downstream assays.

#### eVLP treatment of stem cell-derived islets

On stage 6, day 7, cultures were dissociated into single-cell suspensions. Aliquots of approximately 5 × 10^5^ cells in stage 6 medium were transferred to ultra-low-attachment 24-well plates and exposed to 10 μL of eVLPs delivering guide 1 with SpCas9-ABE7.10 or SpCas9-ABE8e for 6 h at 37 °C. Each treated aliquot was then transferred to one well of a six-well plate and supplemented with stage 6 medium to a final volume of 5 mL. Cultures were maintained at 37 °C on an Orbi-Shaker at 100 rpm to promote three-dimensional aggregate formation and recovery until the day of assay.

#### eVLP delivery reporter assay

To estimate the proportion of stem cell-derived islet cells reached by a single eVLP exposure, stage 6 cells were dissociated and treated for 6 h with eVLPs packaging green fluorescent protein (GFP) in place of the base editor, so that the particles delivered nascent fluorescent protein rather than any editor or nucleic acid cargo. Particle volume, medium and incubation conditions matched the editing treatments. Cells were then collected, dissociated, stained with a viability dye and analysed by flow cytometry. The intrinsically GFP-positive fraction was expressed as a percentage of gated viable singlets, with the gate set on untreated cells from the same differentiation. This assay establishes the fraction of the preparation that a single particle exposure reaches, which suggests the editing efficiency attainable in the stem cell-derived islet assays.

#### Targeted amplicon sequencing and editing analysis

Genomic DNA was extracted with the DNeasy Blood and Tissue Kit (Qiagen, 69504). Amplicon libraries were prepared by two rounds of PCR with Q5 High-Fidelity DNA Polymerase (New England Biolabs, M0491). The first PCR used locus-specific primers carrying universal 5′ adapter tails, forward ACACTCTTTCCCTACACGACGCTCTTCCGATCT and reverse GTGACTGGAGTTCAGACGTGTGCTCTTCCGATCT, and ran for 30 cycles at an annealing temperature of 68 °C for all loci, with all other cycling parameters as recommended by the manufacturer. Products were purified with SPRIselect beads (Beckman Coulter, B23317) at 1.0× bead-to-sample volume. The second PCR ran for nine cycles to add one unique dual-index pair per library, and indexed products were purified at 0.8×, pooled and assessed on an Agilent Bioanalyzer.

Two sequencing workflows were applied to these libraries. On-target editing efficiency and bystander conversion in iPSCs and neural progenitor cells, including guide screening, were quantified by amplicon sequencing on an Illumina MiSeq, supplemented for a subset of samples by Nanopore amplicon sequencing. Nominated off-target loci were deep-sequenced on Illumina MiSeq and NovaSeq platforms. Illumina sequencing was performed at the Washington University School of Medicine Genome Technology Access Center (RRID:SCR_001030). Candidate loci and locus-specific primers are listed in Table S1A, and the indexing primers in Table S1B.

Editing was quantified with CRISPResso2 v2.3.4 in base-editor mode using whole-amplicon quantification^51^. At each reference adenine, conversion frequency was the number of intended conversion calls divided by all A, C, G and T calls with Phred quality of 30 or greater, with intended conversions scored as A→G on the editable strand or T→C in the opposite reference orientation. The primary editing window comprised guide-aligned positions 3 to 11, with position 1 at the PAM-distal end, and genomic adenines aligned as insertions relative to the guide were included where they fell within this window. To describe how corrective and bystander conversions co-occur on the same molecule, callable on-target reads were additionally classified by editing haplotype as unedited, target adenine A_6_ alone, A_6_ with one or with two bystander conversions, bystander conversion without A_6_, or other outcomes including insertions and deletions; class fractions are reported per sample as a proportion of callable reads.

#### Structural modeling and prediction of folding free-energy changes

Local structures of the *WFS1* region containing the corrective and bystander positions were predicted with AlphaFold 3 using the AlphaFold Server^52^. Sequences spanning residues 527 to 581 of wolframin, numbered against the protein encoded by RefSeq transcript NM_006005.3, were submitted as single-chain inputs carrying the wild-type sequence, p.Arg558Cys, p.Leu556Pro, p.Leu557Pro, or p.Leu556Pro with p.Leu557Pro, and the top-ranked model was retained for each. Changes in folding free energy were then calculated with FoldX v5.1^53,54^: each model was energy-minimized with RepairPDB, and substitutions were introduced with BuildModel using five independent runs per transition at pH 7.0, 298 K and 0.05 M ionic strength. ΔΔG is reported in kcal/mol as the mean of the five runs with the standard deviation across runs, which reflects run-to-run variation of the algorithm on a fixed backbone rather than the accuracy of the method, approximately 0.5 kcal/mol for FoldX^55^.

The wild-type-to-mutant transition introduces the substitution on the wild-type backbone and corresponds to a bystander conversion arising on an otherwise corrected allele. Substitutions are described relative to the accuracy of the method: absolute values of 0.5 kcal/mol or less as no predicted change in stability, above 0.5 to 1.0 kcal/mol as mild, and above 1.0 kcal/mol as significant, with positive values destabilizing and negative values stabilizing. These are descriptions of predicted energy magnitude rather than statistical classifications.

#### Candidate off-target nomination, prioritization and verification

Candidate off-target sites for the *WFS1* p.Arg558Cys SpCas9 guide were identified against the human GRCh38 (hg38) assembly using CRISPRseek v1.52.0^33^, GuideScan2 v2.2.1^32^ and the Integrated DNA Technologies CRISPR-Cas9 guide RNA design checker, which returned 958, 36 and 100 records respectively. CRISPRseek and GuideScan2 were run locally, allowing up to four and three protospacer mismatches, and the Integrated DNA Technologies export contained the top 100 predictions, including sites with DNA or RNA bulges. Records included NGG and NAG PAMs.

Coordinates were harmonized across tools. CRISPRseek and GuideScan2 predictions on the same primary chromosome were merged by interval overlap, and Integrated DNA Technologies point coordinates were matched to those intervals with tolerances of 1 and 3 base pairs respectively. Loci were classified as exonic in a protein-coding transcript, genic noncoding or intronic, or intergenic using UCSC RefSeq (refGene) and Ensembl annotations.

Tiers were assigned from the minimum mismatch count reported by any tool. Tier 1 comprised primary-chromosome loci with two or fewer mismatches, loci with three mismatches that were either exonic in a protein-coding transcript or supported by at least two tools, and exonic loci with four mismatches supported by two tools. Tier 2 comprised the remaining primary-chromosome loci with three or fewer mismatches or a genic annotation, and Tier 3 all remaining loci, including non-primary scaffold records. All 51 Tier 1 candidates were selected for targeted sequencing, comprising 15 exonic, 23 genic noncoding or intronic and 13 intergenic loci. Amplicons were generated from untreated and editor-treated iPSC and neural progenitor cultures and deep-sequenced as described above. Four loci, OT012, OT029, OT046 and OT047, were excluded for inadequate amplification or coverage, leaving 47 for quantification.

Three distinct measures were calculated for each locus. Mean adenine editing was the arithmetic mean of conversion frequencies across eligible adenines within a sample, followed by an equally weighted mean across biological samples. Maximum single-adenine editing was the highest group-mean conversion frequency at any eligible adenine, with replicate and untreated-reference values taken at that position. Edited-read fraction was the proportion of reads carrying at least one intended conversion among reads with a callable Q30 base at every eligible adenine in the window. The analysis combined a minimum of three independent biological experiments. Untreated W293 neural progenitor cells served as the patient-line background reference, and untreated AN1.1 neural progenitor cells as a separate non-isogenic comparator.

#### Bulk RNA sequencing and analysis

Forty neural progenitor samples were submitted to Plasmidsaurus in two orders of 24 and 16. Each sample comprised cells from one 24-well-plate well collected in approximately 50 μL of 1× DNA/RNA Shield (Zymo Research). Groups included AN1.1, untreated W293, and bulk eVLP-treated W293-ABE7.10 and W293-ABE8e populations under vehicle, thapsigargin (100 nM, 24 h) or tunicamycin (1 μg/mL, 24 h) conditions. Thapsigargin and tunicamycin samples were processed in separate orders, with seven untreated W293 culture-well libraries shared across the two orders to anchor the order effect. The provider performed Illumina-based, UMI-tagged 3′ end RNA sequencing; assessed read quality with FastQC v0.12.1; filtered reads with fastp v0.24.0 at a minimum Phred score of 15 and minimum length of 50 bases^56^; aligned to the GRCh38.p14 primary assembly with STAR v2.7.11 using its default annotation release^57^; deduplicated with UMIcollapse v1.1.0; and quantified with featureCounts v2.1.1 using strand-specific exon and 3′ UTR counting with fractional assignment of multimapping reads^58^.

Count matrices were merged by gene identifier, retaining fractional counts. ERCC features were excluded, joint edgeR filterByExpr filtering retained 20,644 genes across 40 samples, and libraries were jointly normalized by trimmed mean of M-values. Differential expression was tested in edgeR v4.10.1^59^ using robust quasi-likelihood models with cell-group-by-treatment and sequencing order as terms (∼0 + group + order), the order term being estimated from the untreated W293 samples shared between submissions. Limma-adjusted log₂ counts per million were used for visualization and per-sample scoring^60^, and baseline, stress-response and difference-in-differences contrasts were evaluated at a Benjamini-Hochberg false discovery rate below 0.05 within each contrast. The panel of nine canonical unfolded protein response target genes was analysed separately, using three independent vehicle-treated culture-well libraries per group from the first sequencing order, by one-way analysis of variance with Tukey-adjusted post-hoc comparisons on log₂ counts per million, against AN1.1 for untreated W293 and against untreated W293 for each edited group.

Preranked enrichment used fgsea v1.38.0^61^ with signed square-root quasi-likelihood F statistics across MSigDB Hallmark^62^, Reactome and Gene Ontology biological-process collections retrieved with msigdbr v26.1.0^63^, using 10,000 permutations and Benjamini-Hochberg adjustment within each contrast and collection. Set-size limits were 15 to 500 genes, reduced at the lower bound for the prespecified Wolfram and ER-stress modules so that the smallest module, including the 12-gene Reactome ATF6 pathway, was retained; those modules were assessed separately with FRY. For transcriptomic rescue, the disease effect was defined as W293 versus AN1.1 and the correction effect as an edited population versus W293, so that opposite effect directions indicate movement toward the healthy reference and the through-origin regression slope summarizes reversal of the disease signature. Baseline rescue geometry was computed over genes meeting a false discovery rate below 0.05 and absolute log₂ fold change of at least 0.25 in the disease contrast; the stress-response geometry substituted the thapsigargin or tunicamycin difference-in-differences estimates for both axes. The expression heatmap used genes meeting a false discovery rate below 0.05, absolute log₂ fold change above 1 and mean normalized count of at least 50 in the untreated W293 versus AN1.1 contrast, z-scored across the untreated first-order libraries and grouped by the direction of the disease effect. Leading-edge gene sets were defined from the disease contrast and followed unchanged into both editor contrasts.

#### Plate-based cellular assays and normalization

Neural progenitor and iNeuron assays compared AN1.1 controls, untreated patient cultures, and patient cultures treated with ABE7.10 or ABE8e. Cells were generally plated at 2-3 × 10^4^ cells per well in 96-well plates, and assays were performed under basal conditions unless indicated. For neural progenitor stress experiments, 100 nM thapsigargin was applied for 24 h before caspase-3/7, live-to-dead ratio, intracellular reactive oxygen species, extracellular hydrogen peroxide and total NAD measurements.

All plate-based signals were acquired on a BioTek Synergy H1 reader and blank-subtracted. The following assays were performed according to the manufacturers’ instructions: caspase-3/7 activity, viability and cytotoxicity using the ApoTox-Glo Triplex Assay (Promega, G6320); intracellular oxidant-associated fluorescence using CM-H2DCFDA (Invitrogen, C6827), including dye loading and de-esterification; mitochondrial membrane potential in neural progenitor cells and iNeurons using TMRE (Invitrogen, T669); total cellular NAD (NAD+ and NADH) using the NAD/NADH-Glo Assay (Promega, G9071); extracellular hydrogen peroxide using the ROS-Glo H2O2 Assay (Promega, G8820); and reduced glutathione using the GSH-Glo Glutathione Assay (Promega, V6911).

For caspase measurements, cells were plated at 2 × 10^4^ cells per well 48 h before assay, and viability and cytotoxicity fluorescence were read before addition of the caspase reagent and luminescence acquisition. Caspase-3/7 activity was expressed as luminescence divided by viability fluorescence, and the live-to-dead ratio as viability fluorescence divided by cytotoxicity fluorescence from the same well. Intracellular reactive oxygen species, total NAD, extracellular hydrogen peroxide, glutathione, plate-based TMRE readouts and cytosolic calcium recordings were normalized to double-stranded DNA measured with Quant-iT PicoGreen (Invitrogen, P11496). Double-stranded DNA was measured either in the same well after signal acquisition or in parallel wells plated alongside the assay wells; samples were lysed, frozen at -80 °C and thawed before quantification according to the manufacturer’s instructions. Normalized cellular readouts were expressed relative to AN1.1.

#### Flow cytometry

Neural progenitor cells were dissociated with Accutase to single-cell suspensions. For apoptosis measurements, cells were stained with FITC Annexin V from the Dead Cell Apoptosis Kit (Invitrogen, V13242) and Live-or-Dye 665/685 (Biotium, 1:1,000). For mitochondrial membrane potential, cells were stained with TMRM (Invitrogen, T668), MitoTracker Green FM for Flow Cytometry (Invitrogen, M46750) and Live-or-Dye 665/685. Staining followed the reagent manufacturers’ instructions. Samples were acquired on a Cytek spectral flow cytometer and analysed in FlowJo v10.8.1. Debris was excluded using forward and side scatter, followed by singlet selection, and unstained and single-stain controls were used for gating.

Annexin V and viability-dye quadrants identified live, early apoptotic, late apoptotic or dead, and Annexin V-negative dead populations, with frequencies expressed as percentages of gated singlets. For mitochondrial membrane potential, two quantities were reported from viable singlets: the geometric mean TMRM fluorescence, and the fraction of viable singlets positive for both MitoTracker Green and TMRM, with MitoTracker Green used to index mitochondrial content. Representative contour plots are displayed with MitoTracker Green on the horizontal axis and TMRM on the vertical axis.

For endocrine marker analysis, stem cell-derived islet clusters were dissociated into single cells, fixed, permeabilized and stained for NKX6.1 (clone F55A12, Developmental Studies Hybridoma Bank; 1:300) and C-peptide (clone GN-ID4-S, Developmental Studies Hybridoma Bank; 1:300). Viable singlets were gated on scatter properties before fixation-compatible analysis, and quadrant frequencies were expressed as percentages of gated singlets. Staining was performed on AN1.1 and on the patient-derived lines W273 and W261 after the six-stage differentiation, with each line differentiated in at least two independent batches.

#### Live-cell calcium imaging

Neural progenitor cells were plated in imaging-compatible plates and loaded with the cytosolic calcium indicator Calbryte 520 AM at 4 μM (AAT Bioquest, 20651) for 45 min, washed and allowed to recover before acquisition. For endoplasmic reticulum store-release measurements, baseline fluorescence was recorded in calcium-free HBSS containing EGTA, after which 1 μM thapsigargin was added acutely in the same calcium-free buffer to trigger the release of endoplasmic reticulum calcium in the absence of extracellular calcium entry. Calcium traces and the derived area under the curve were normalized to double-stranded DNA measured as described above, and the integrated cytosolic calcium response was expressed as the area under the curve after subtraction of a trace-specific prestimulation baseline. Extended recordings showing baseline with calcium and the store-operated calcium entry response began in calcium-containing baseline medium, continued through exchange into calcium-free buffer with EGTA and store depletion with 1 μM thapsigargin, and concluded with readdition of extracellular calcium, which triggers store-operated calcium entry after store depletion. Neural recordings were acquired on a BioTek Synergy H1 plate reader in kinetic mode at an acquisition interval of approximately 300 ms, with buffers exchanged by the instrument’s injectors so that calcium-free buffer, thapsigargin and calcium readdition were delivered during continuous recording.

Stem cell-derived islets were loaded with 4 μM Calbryte 520 AM for 30 min at 37 °C, washed and allowed to recover for 10 min. Confocal imaging used a Zeiss LSM 980 with a 10x objective and an acquisition interval of approximately 300 ms. Recordings lasted 20 min, comprising approximately 5 min in 2 mM glucose followed by perfusion with 20 mM glucose. Fluorescence was extracted in Fiji from approximately 30 individual-cell regions of interest per islet and summarized as an islet-level trace^64–66^. Displayed traces retained raw fluorescence and were summarized as mean plus or minus standard error of the mean. Area under the curve was calculated over the full recording after subtracting a trace-specific baseline defined from the prestimulation period. Individual-cell regions of interest are subsamples of one islet, and each islet was treated as a biological replicate for area-under-the-curve comparisons.

#### Mitochondrial respiration

Neural progenitor cells were seeded at 3 × 10^4^ cells per well in Matrigel-coated Seahorse 96-well microplates. Respiration was measured on an Agilent Seahorse XFe96 with the Seahorse XF Cell Mito Stress Test Kit (Agilent, 103015-100). Oxygen consumption and extracellular acidification were recorded at baseline and after sequential addition of oligomycin at 1.5 μM, FCCP at 1.5 μM and rotenone with antimycin A at 0.5 μM, each as a final well concentration; the FCCP concentration was titrated for these cultures, and all other medium and assay conditions followed the kit recommendations. Respiratory parameters were calculated using the manufacturer’s definitions and normalized to PicoGreen double-stranded DNA measured in the same wells. Serial instrument readings within a well are technical measurements, and independently grown cultures are the biological units.

#### Glucose-stimulated insulin secretion

Static glucose-stimulated insulin secretion was performed using approximately 15-30 aggregated stem cell-derived islet clusters per sample in transwell inserts (MilliporeSigma, PIXP01250). Clusters were washed in Krebs-Ringer buffer and transferred sequentially to 1 mL buffer containing 2 mM glucose for equilibration, fresh 2 mM glucose for basal secretion, and 16.7 mM glucose for stimulated secretion, each incubation lasting 1 h at 37 °C and 5% carbon dioxide. Basal and stimulated supernatants were retained for insulin measurement. Insulin was quantified using the Lumit Insulin Immunoassay (Promega, W8010) according to the manufacturer’s instructions on a BioTek Synergy H1 reader. Total insulin was extracted from the corresponding clusters using 70% ethanol with 1.5% HCl, and extracts were diluted 1:20 and measured with the same assay. Secreted insulin was expressed as a percentage of total insulin content, accounting for sample volumes and dilution factors, and the glucose stimulation index was calculated as insulin secretion at 16.7 mM divided by secretion at 2 mM glucose.

### QUANTIFICATION AND STATISTICAL ANALYSIS

#### Experimental replication and statistical analysis

Data are presented as the mean plus or minus standard error of the mean unless stated otherwise.

##### Biological replicates

Each independently grown culture is treated as one biological replicate and contributes a single point to the corresponding plot. Technical duplicate wells were measured and averaged to generate the single value used for analysis, so that no culture contributes more than one observation to a comparison. For flow cytometry, each independently prepared and stained sample is one biological replicate. For targeted amplicon sequencing, each independently treated, PCR amplified, and separately sequenced culture is one biological replicate. For stem cell-derived islet calcium imaging, each islet is one biological replicate, and the approximately 30 single-cell regions of interest within an islet were averaged into a single islet-level trace. For static insulin secretion, approximately 15 to 30 islets per line is one biological replicate.

##### Independent differentiations

Each assay was performed across two to four independent differentiations, every one of them initiated on a separate date from a separately expanded iPSC culture. The independent differentiations gave concordant results, and the biological replicates shown are representative of those differentiations. The number of independent differentiations and the number of biological replicates per condition are stated in each figure legend.

##### Statistical tests

Group comparisons used ordinary one-way or two-way analysis of variance with Tukey or Sidak multiple-comparison correction in GraphPad Prism, as applicable, and P below 0.05 was considered significant. The nine-gene unfolded protein response panel was tested by one-way analysis of variance with Tukey-adjusted comparisons on log₂ counts per million. Genome-wide RNA sequencing inference used the edgeR and fgsea false-discovery-rate criteria described above. Significance is indicated as NS, *P* > 0.05; *P ≤ 0.05; **P ≤ 0.01; ***P ≤ 0.001; ****P ≤ 0.0001. For fgsea contrasts the same symbols denote false-discovery-rate thresholds.

## Acknowledgements

This work was partly supported by grants from the National Institutes of Health (NIH)/NIDDK (DK132090, DK020579) and philanthropic support from the Auerbach Hyman Fund, Jerome W. Gratenstein Memorial Foundation, the WAV Fund, the Silberman Fund, the Ellie White Foundation for the Rare Genetic Disorders, the Snow Foundation, the Unravel Wolfram Syndrome Fund, the Stowe Fund, the Feiock Fund, the Cachia Fund, the Gildenhorn Fund, the Eye Hope Foundation, the Philipp Fund, Ontario Wolfram League, Associazione Gentian Sindrome di Wolfram Italia, Alianza de Familias Afectadas por el Sindrome Wolfram Spain, Wolfram Syndrome UK, and Association Syndrome de Wolfram France to F. Urano. Research reported in this publication was also supported by the Washington University Institute of Clinical and Translational Sciences grant UL1TR002345 from the NIH/NCATS and the Washington University Diabetes Research Center grant P30DK020579. The content is solely the responsibility of the authors and does not necessarily represent the official view of the NIH. C.L. acknowledges support from the National Science Foundation (NSF) Graduate Research Fellowship Program (GRFP). C.L. was supported by the NIH T32 Translational Research in Biomaterials Training Program (T32EB006359). N.M. was supported by the Rita Levi-Montalcini Postdoctoral Fellowship from the Washington University School of Medicine Center of Regenerative Medicine. S.B. acknowledges support from the Hartwell Individual Biomedical Research Award (The Hartwell Foundation), a Faculty Starter Grant in Translational Medicine (PhRMA Foundation) and the Massachusetts Life Sciences Center. We thank the members of the Urano and Banskota laboratories for discussion and technical support, and Wenhao O. Ouyang for technical expertise with FoldX and for intellectual input. We acknowledge the Washington University Genome Engineering and Stem Cell Center for iPSC derivation, and the Genome Technology Access Center, the Center for Cellular Imaging and the Flow Cytometry Core for technical services. Figures were created with BioRender. We thank the individuals with Wolfram syndrome and their families who participate in the Washington University Wolfram Syndrome Research Clinic and International Registry and the patient iPSC donors, without whom this work would not be possible (https://wolframsyndrome.wustl.edu).

## Author contributions

Conceptualization, S.B. and F.U.; methodology, Z.A.L., J.J.G.P., C.L., and S.B.; investigation, Z.A.L., N.M., and T.L.; formal analysis, Z.A.L. and R.R.; resources, C.L., J.R.M., and F.U.; writing – original draft, Z.A.L.; writing – review and editing, all authors; visualization, Z.A.L.; supervision, S.B., M.S.R., J.R.M., and F.U.; funding acquisition, S.B., M.S.R., and F.U.

## Declaration of generative AI and AI-assisted technologies in the manuscript preparation process

During the preparation of this work, the authors used ChatGPT and Claude to improve the scientific tone of the manuscript. After using these tools, the authors reviewed and edited the content as needed and take full responsibility for the content of the published article.

---

**Figure S1.**
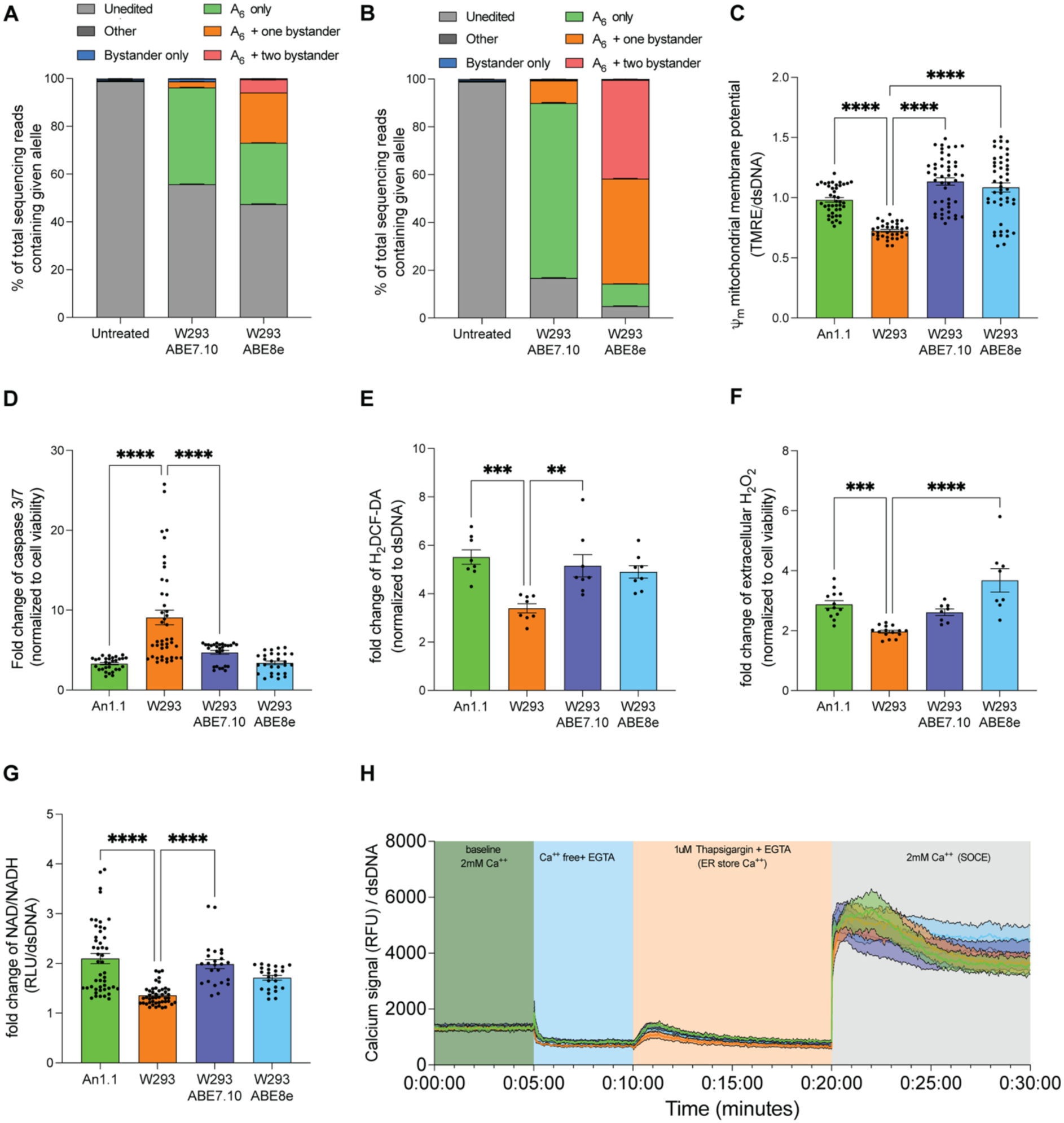
Editing-product composition in W293 iPSCs and NPCs and complementary functional assays. A, Read-level editing-product classes in W293 iPSCs after a single 48-h exposure to ABE7.10 or ABE8e eVLPs, quantified in the bulk populations carried forward to differentiation. Stacked fractions distinguish unedited reads, target A_6_ conversion alone, A_6_ with one or two bystander conversions, bystander conversion without A_6_ correction and other outcomes. As in B, the categories describe haplotypes of callable molecules rather than independent cells. Three independent editing experiments served as biological replicates, each quantified in its own sequencing run (n = 3). B, Read-level editing-product classes after ABE7.10 or ABE8e eVLP treatment of W293 NPCs. Stacked fractions distinguish unedited reads, target A_6_ conversion alone, A_6_ with one or two bystander conversions, bystander conversion without A_6_ correction and other outcomes. The categories describe haplotypes of callable molecules rather than independent cells. Six independent editing experiments served as biological replicates, each quantified in its own sequencing run (n = 6). C, Plate-reader based TMRE mitochondrial membrane-potential fluorescence normalized to dsDNA in AN1.1, W293 and bulk-edited W293 NPCs. Each point is a plotted assay observation. Values are from the baseline condition for AN1.1, W293 and bulk-edited NPCs, without pre-treatment. D–G, Caspase-3/7 activity normalized to viability (D), intracellular H₂DCFDA fluorescence normalized to dsDNA (E), extracellular H₂O₂ normalized to viability (F), and total cellular NAD (NAD⁺ + NADH) normalized to dsDNA (G) after 100 nM thapsigargin for 24 h. Values are expressed relative to AN1.1 as labeled. H, Full cytosolic calcium time course reported by Calbryte 520 AM, recorded in calcium-containing baseline medium, followed by calcium-free buffer with EGTA, 1 μM thapsigargin in calcium-free buffer to deplete ER stores, and calcium readdition to assess store-operated calcium entry. AN1.1 is a non-isogenic healthy comparator. As for the W293 data in Figure 2, two independent differentiations produced 6 to 12 independently grown NPC cultures per condition for each functional assay shown here. For the GraphPad Prism comparisons shown, NS, *P* > 0.05; *P ≤ 0.05; **P ≤ 0.01; ***P ≤ 0.001; ****P ≤ 0.0001.

**Figure S2.**
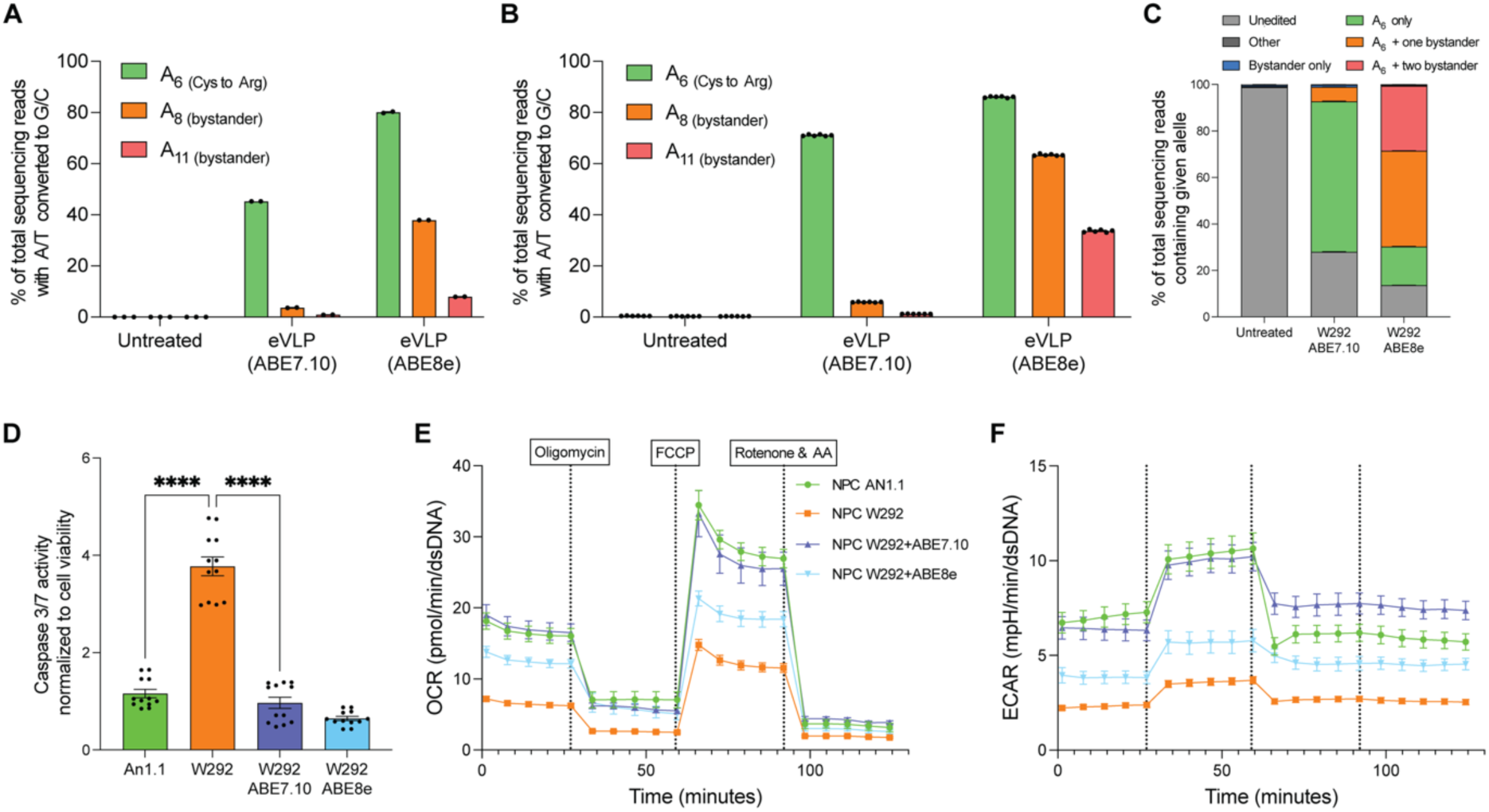
Editing and functional responses in W292. A,B, Target A_6_ and bystander A_8_ and A_11_ conversion after ABE7.10 or ABE8e eVLP delivery into W292 iPSCs (A) and differentiated NPCs (B). Bars and points show the sequenced preparations displayed in each panel. Three independent editing experiments, each quantified in its own sequencing run (n = 3). C, Composition of callable W292 NPC amplicon reads by editing haplotype. Stacked bars distinguish unedited reads, A_6_-only correction, A_6_ with one or two bystander conversions, bystander-only conversion and other outcomes for each editor. Three independent editing experiments, each quantified in its own sequencing run (n = 3). D, Caspase-3/7 activity normalized to viability in AN1.1, untreated W292 and edited W292 NPCs. Individual points and mean ± s.e.m. are shown. E,F, Oxygen-consumption rate (OCR; E) and extracellular-acidification rate (ECAR; F) during the Seahorse mitochondrial stress test, with sequential oligomycin, FCCP and rotenone/antimycin A injections. Rates were normalized to dsDNA. W292 and W293 are sibling donor lines; AN1.1 is a non-isogenic healthy comparator. Serial instrument readings are technical measurements. Two independent differentiations contributed 6 to 12 independently grown cultures per condition for the functional assays in D–F. Statistical tests are as in Figure 2. For the GraphPad Prism comparisons shown, NS, *P* > 0.05; *P ≤ 0.05; **P ≤ 0.01; ***P ≤ 0.001; ****P ≤ 0.0001.

**Figure S3.**
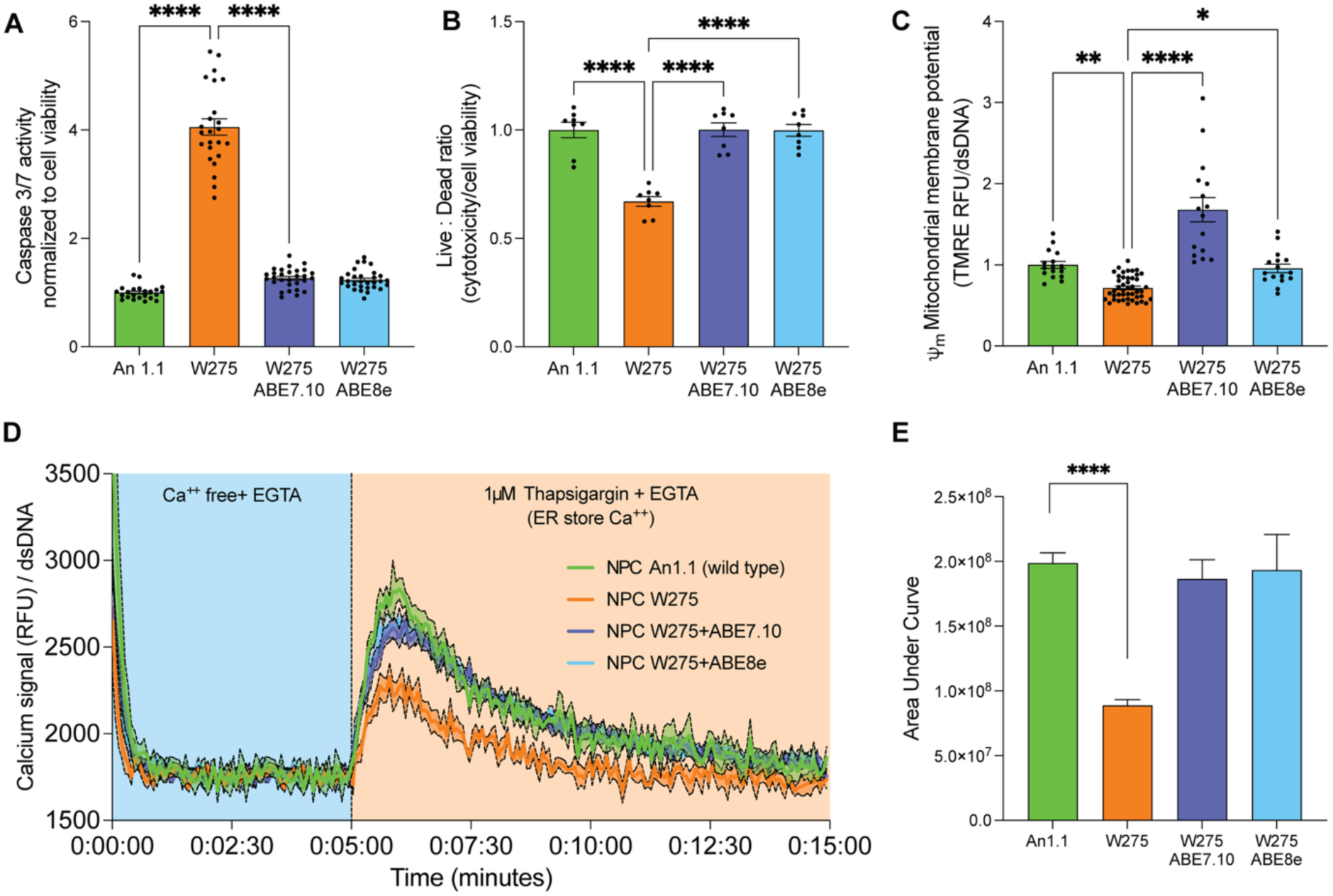
Functional responses in W275 NPCs. A,B, Caspase-3/7 activity normalized to viability (A) and the live-to-dead ratio from paired viability and cytotoxicity signals (B) in AN1.1, untreated W275 and ABE7.10- or ABE8e-edited W275 NPCs. C, Plate-reader TMRE mitochondrial membrane-potential fluorescence normalized to dsDNA in the same cell groups. Individual points and group means with error bars are displayed. D,E, Cytosolic calcium response reported by Calbryte 520 AM in calcium-free buffer with EGTA, followed by 1 μM thapsigargin to release ER-stored calcium (D), and the corresponding area under the curve (E). AN1.1 is a non-isogenic healthy comparator. Two independent differentiations contributed 6 to 12 independently grown cultures per condition for the functional assays shown. In D the calcium trace shows the s.e.m. as upper and lower boundaries; in E the s.e.m. is shown as error bars. For the GraphPad Prism comparisons shown, NS, *P* > 0.05; *P ≤ 0.05; **P ≤ 0.01; ***P ≤ 0.001; ****P ≤ 0.0001.

**Figure S4.**
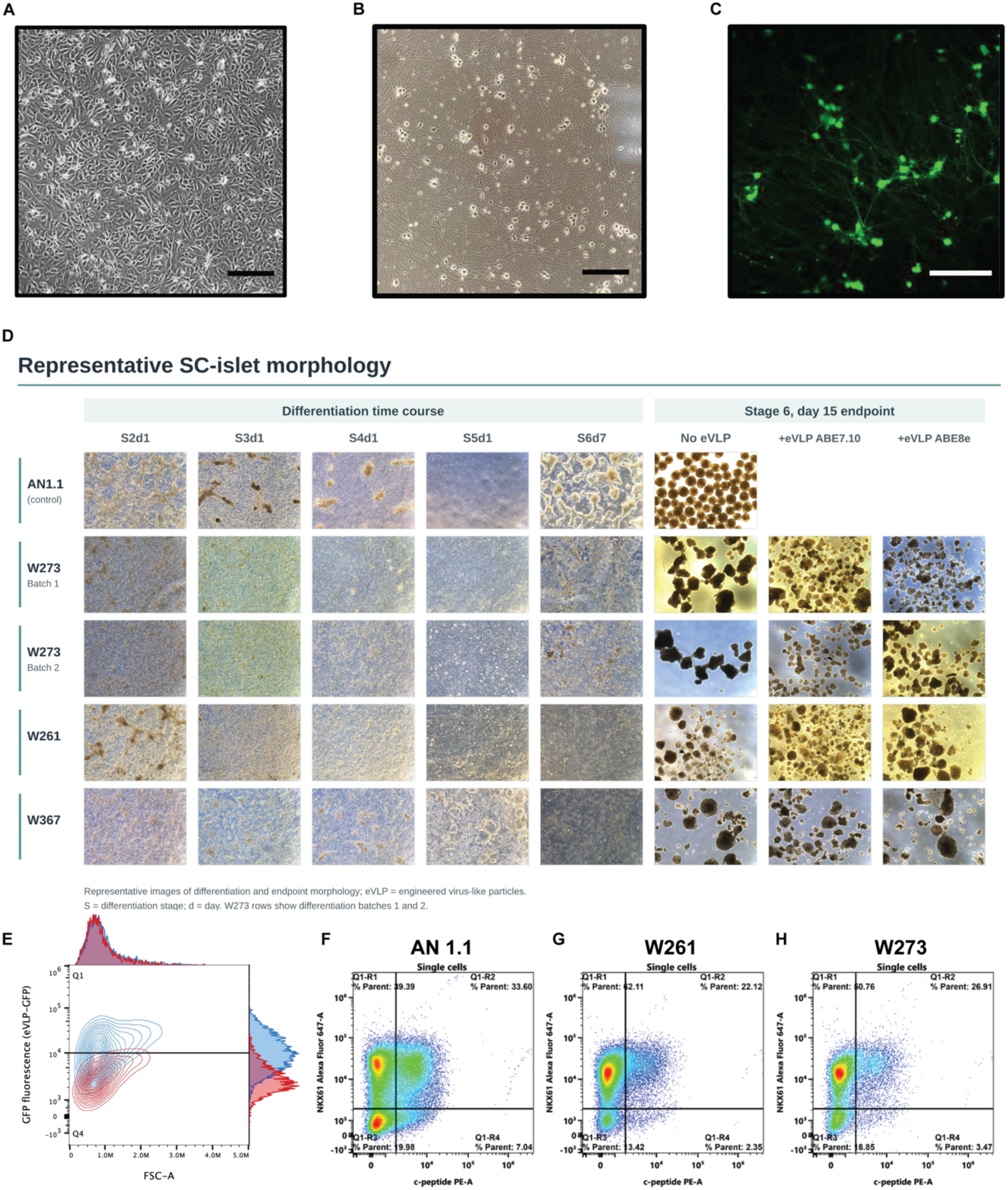
Morphology, differentiation and eVLP delivery across patient-derived cell models. A–C, Representative phase-contrast images of NPCs (A) and iNeurons (B), and fluorescence imaging of iNeurons during the store-operated calcium-entry phase (C). Scale bars of 100 μm are shown in the images. D, Representative morphology across the six-stage SC-islet differentiation protocol. Images show AN1.1 and patient-derived W273, W261 and W367 cultures at the indicated stages and stage-6 day-15 aggregates under the displayed mock and editor-treatment conditions. E, Representative flow-cytometry contour and marginal fluorescence distributions after a single transient eVLP–GFP exposure of SC-islet-derived cells. Approximately 50% of gated viable singlets were GFP-positive at 6 h in this feasibility experiment. F–H, Representative flow-cytometry dot plots of NKX6.1 and C-peptide expression among viable singlets after six-stage differentiation in the healthy control AN1.1 (F) and two patient-derived Wolfram lines (G, W273 patient line, and H, W261 patient line). Quadrant percentages are printed in the panels. Each patient line was differentiated in at least two independent batches, and representative images were taken during the differentiation course.

**Figure S5.**
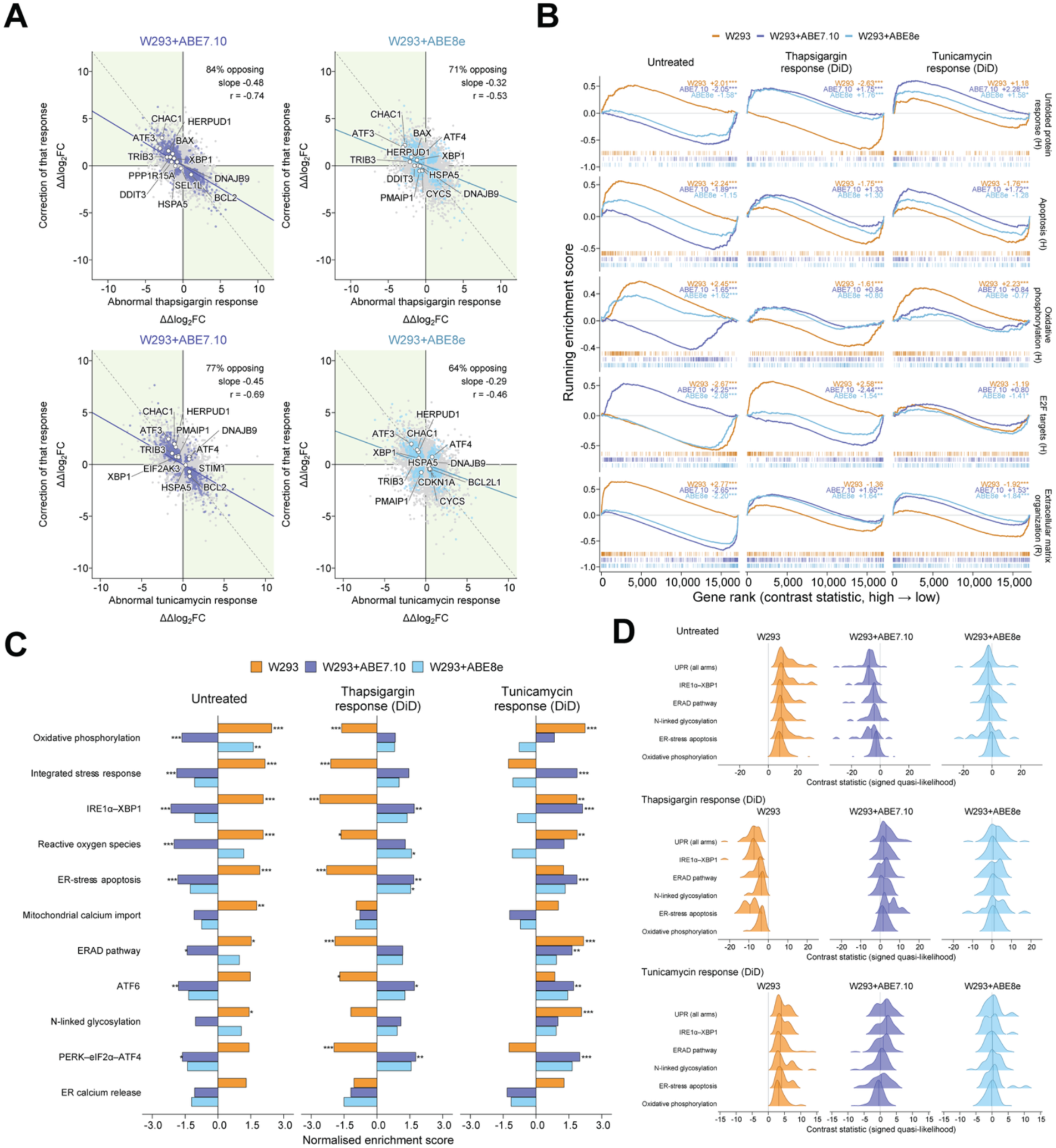
Extended transcriptomic analysis of ER-stress responses in W293 NPCs. A, Rescue geometry under thapsigargin (top) and tunicamycin (bottom) for ABE7.10 (left) and ABE8e (right). The horizontal axis is the abnormal W293-versus-AN1.1 stress response, and the vertical axis is the edited-versus-W293 correction of that response; both are difference-in-differences log₂ fold changes. Opposite signs place a gene in the shaded quadrants and indicate movement toward the AN1.1 response. The dashed y = −x line denotes complete reversal; solid lines are fitted correction slopes. Percentages and correlations are indicated in the panels. B, Preranked running-enrichment curves for five published gene sets across baseline, thapsigargin and tunicamycin responses. Orange, W293 versus AN1.1; purple and light blue, each edited W293 population versus untreated W293. Ticks mark gene-set members in the ranked list; normalized enrichment scores (NES) and FDR values are printed. Stress-response contrasts use difference-in-differences models. C, NES from eleven published hallmark, Reactome and Gene Ontology Biological Process sets spanning proteostasis, apoptosis, glycosylation, calcium and mitochondrial programs. Columns show baseline and the thapsigargin and tunicamycin difference-in-differences responses. Correction bars opposite the orange disease bar indicate an opposing pathway direction. Row labels are shortened; exact published set identifiers and membership are given in the accompanying gene-set source table. D, Distribution of signed edgeR quasi-likelihood ranking statistics for leading-edge genes from six published ER-stress sets at baseline and under the two stress-response contrasts. Each set’s leading edge was defined from the disease contrast and then followed unchanged in both editor contrasts; vertical marks indicate medians. The horizontal scale varies between the three response blocks. The joint edgeR model included cell group, treatment and sequencing order. Preranked fgsea used 10,000 permutations and Benjamini–Hochberg FDR adjustment within each contrast and collection. The minimum gene-set size was eight where required to retain the 12-gene Reactome ATF6 pathway. NS, FDR ≥ 0.05; *FDR < 0.05; **FDR < 0.01; ***FDR < 0.001.

**Figure S6.**
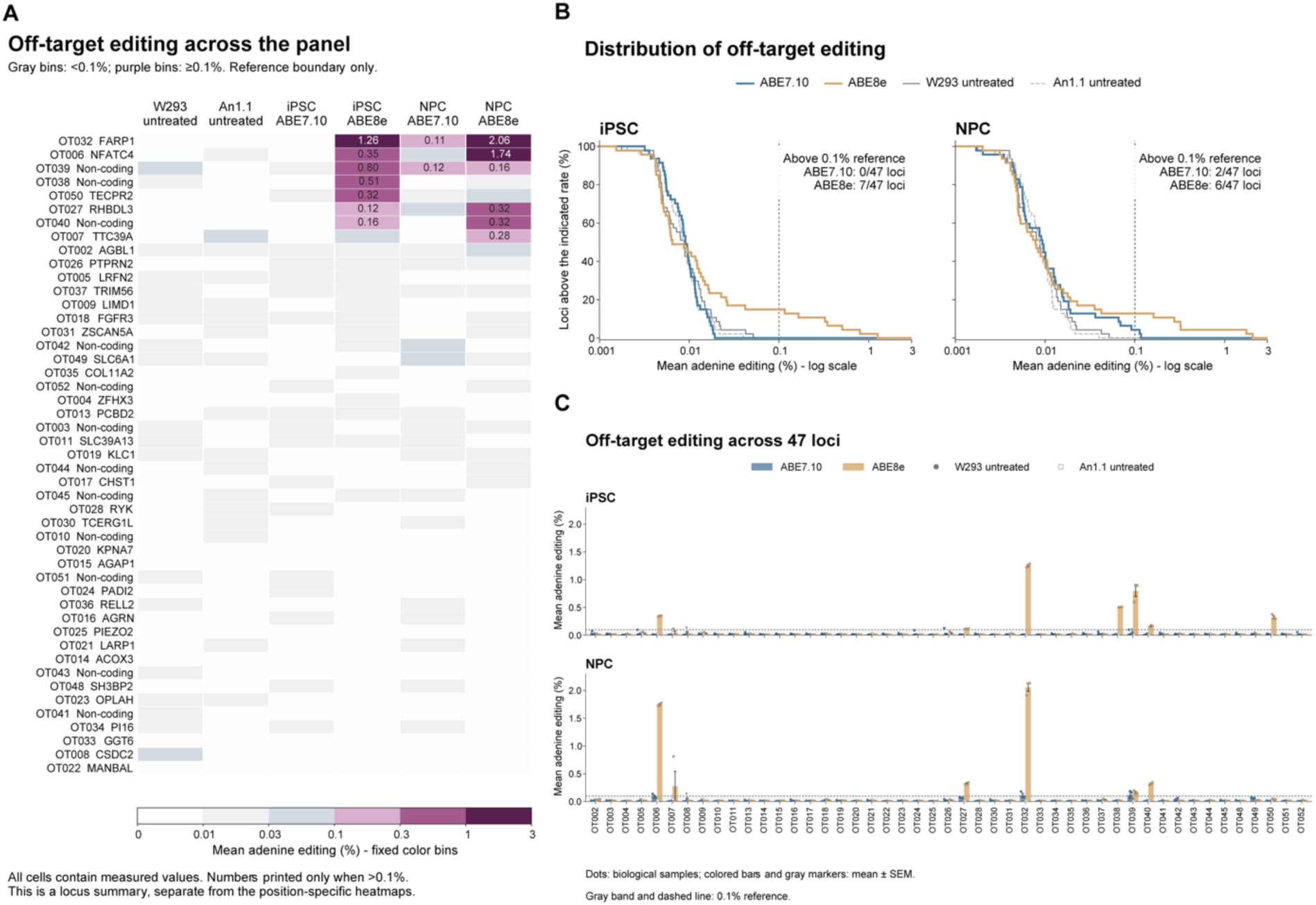
Extended targeted assessment of candidate off-target editing. A, Heatmap of mean adenine conversion across all 47 retained candidate loci in untreated W293 and AN1.1 references and in ABE7.10- or ABE8e-treated iPSC and NPC groups. Fixed gray and purple bins depict the locus means; printed numbers identify values above 0.1%. All cells retain measured values even when a number is omitted. This panel summarizes loci rather than individual guide positions. B, Reverse cumulative distributions of the 47 loci mean editing by cell type and editor. Each curve gives the percentage of candidate loci exceeding the mean editing percentage on the logarithmic horizontal axis. The dashed 0.1% line is a visual reference, not an established sequencing-error floor, detection limit or editing threshold; loci are not biological replicates. C, Mean adenine conversion at every retained locus in iPSCs and NPCs. Colored bars show treated group means ± s.e.m.; individual dots show biological samples. Gray W293 and open AN1.1 symbols remain separate untreated references. Group means equally weight biological samples. Biological n = 9 for iPSC ABE7.10 and n = 3 for the other plotted groups. Mean adenine editing averages position-specific A→G percentages across actual genomic adenines in inclusive guide positions 3–11, including eligible inserted adenines. This locus mean is distinct from the maximum group-mean adenine conversion and from the fraction of callable reads with at least one conversion shown in Figure 6. Four nominated loci failed amplification or coverage quality criteria and were excluded.

**Figure S7.**
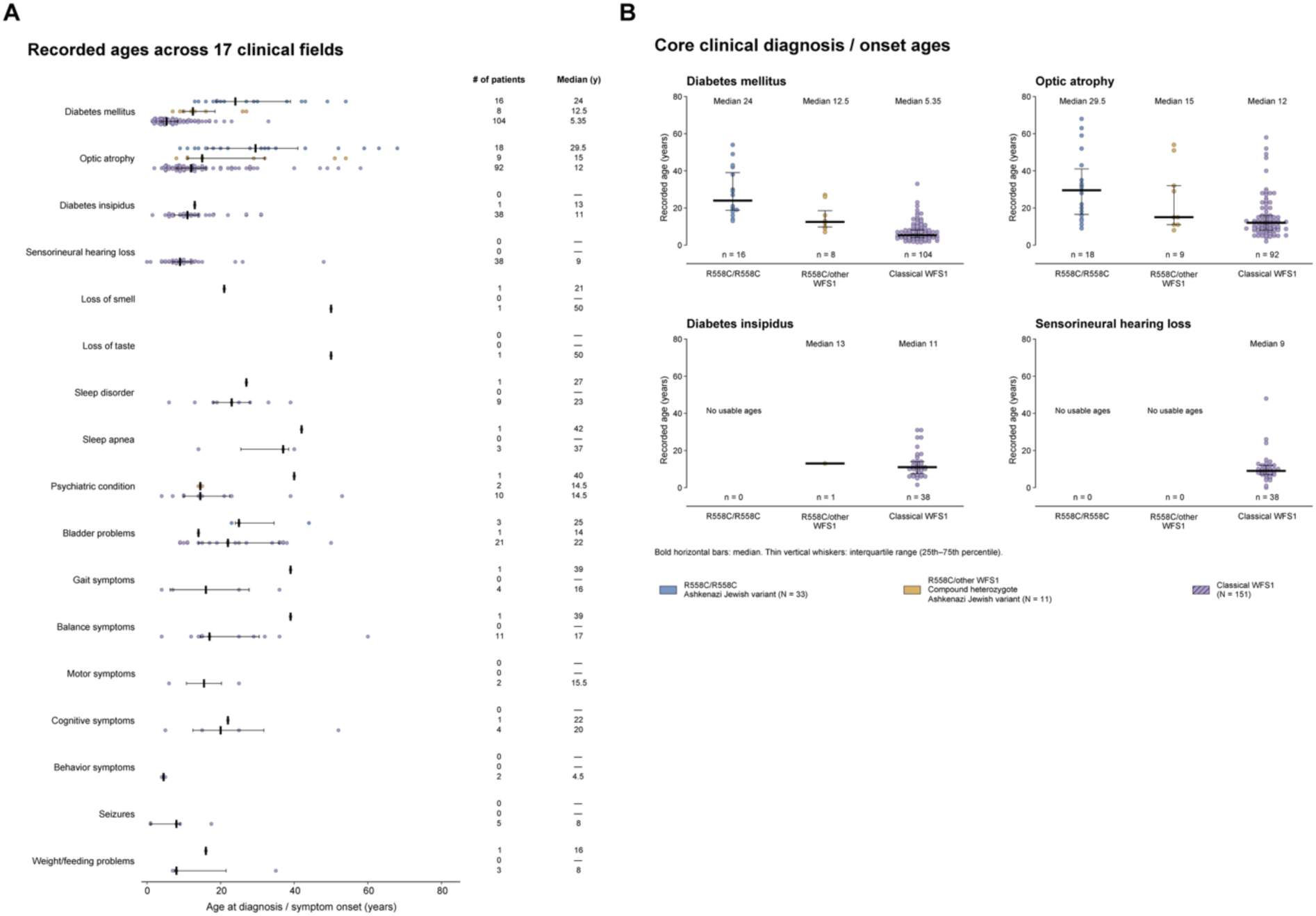
Recorded ages at diagnosis by *WFS1* genotype in the Wolfram registry. A, Recorded age at diagnosis or symptom onset across 17 clinical fields in participants homozygous for *WFS1* p.Arg558Cys (blue; N = 33), reported p.Arg558Cys/other-*WFS1* compound heterozygotes (gold; N = 11), and the registry-supported biallelic non-p.Arg558Cys comparison group (purple; N = 151). Each point represents one symptom-positive participant with a usable recorded age. Black marks show medians and thin whiskers the interquartile range; the right-hand columns give field-specific n and median age. The cohort totals are not the denominators for every field. B, Individual recorded ages and medians for diabetes mellitus, optic atrophy, diabetes insipidus and sensorineural hearing loss in the same genotype groups. Whiskers show the 25th–75th percentiles and are omitted for single observations; they are not confidence intervals. Panel labels give the usable age n for each feature and group. Participants were partitioned by *WFS1* genotype into p.Arg558Cys homozygotes, p.Arg558Cys compound heterozygotes and participants carrying other biallelic *WFS1* variants, using the clinical molecular report on file. A participant entered the analysis only with an unambiguous biallelic genotype, and a manifestation contributed an age only where that age was documented or the manifestation was explicitly recorded as absent. Ages that were unknown, ambiguous, unrecorded or chronologically inconsistent were excluded without imputation; an explicitly recorded age of zero was retained. Registry entries were cross-referenced against the electronic medical record by chart review where clinical documentation was available, and discrepancies between participant-reported and documented ages were rare. Full details are given in Clinical record ascertainment and chart review. Sensorineural hearing loss was presumed when hearing-loss subtype was unrecorded; the confirmed conductive case was excluded. Forty-eight hearing-loss-positive records in the classical *WFS1* group remained untyped. The plotted ages describe affected participants with available records and should not be interpreted as population incidence.

**Figure S8.**
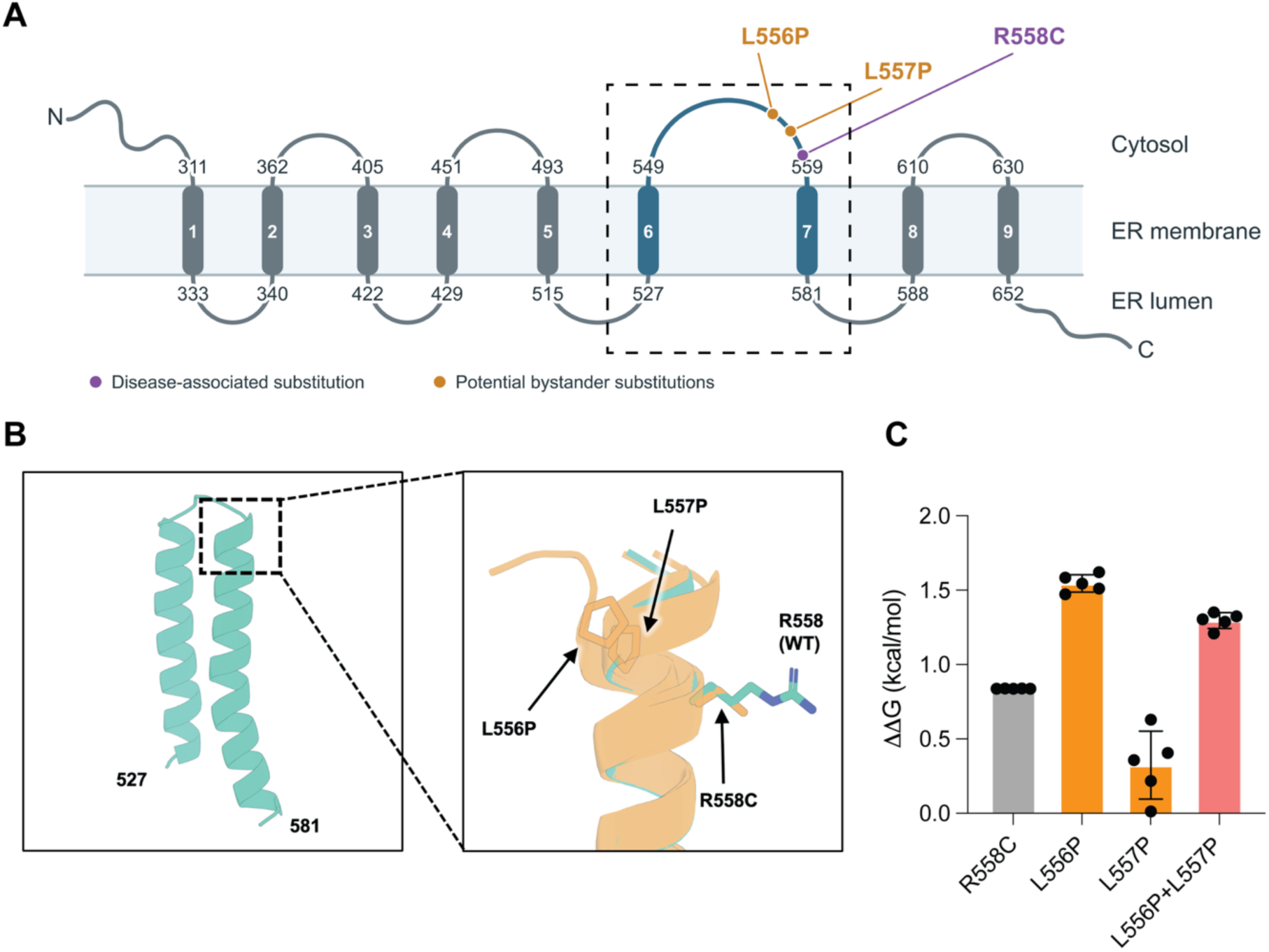
Predicted structural consequences of the corrective and bystander substitutions in wolframin. A, Topology of wolframin in the ER membrane, with the nine predicted transmembrane helices numbered and residue boundaries indicated. The disease-associated substitution p.Arg558Cys (purple) and the two bystander substitutions p.Leu556Pro and p.Leu557Pro (orange) lie in the short cytosolic loop between helices 6 and 7. The dashed box marks residues 527 to 581, the fragment modeled in B and C. B, AlphaFold 3 model of wolframin residues 527 to 581 (left) and detail of the boxed region (right), showing the wild-type model (teal) superimposed on the variant models (orange). Side chains are shown as sticks for the wild-type arginine at position 558, the cysteine substituted at that position, and the prolines substituted at positions 556 and 557. C, Change in folding free energy (ΔΔG, kcal/mol) predicted by FoldX v5.1 for each substitution introduced on the wild-type backbone. Bars show the mean of five independent BuildModel runs with the individual run values overlaid; error bars show the standard deviation across runs, which reflects run-to-run variation of the algorithm on a fixed backbone. p.Leu557Pro is encoded by bystander conversion at protospacer position A_8_ and p.Leu556Pro by conversion at A_11_ (Figures 2A and S1B).

**Table S1.**
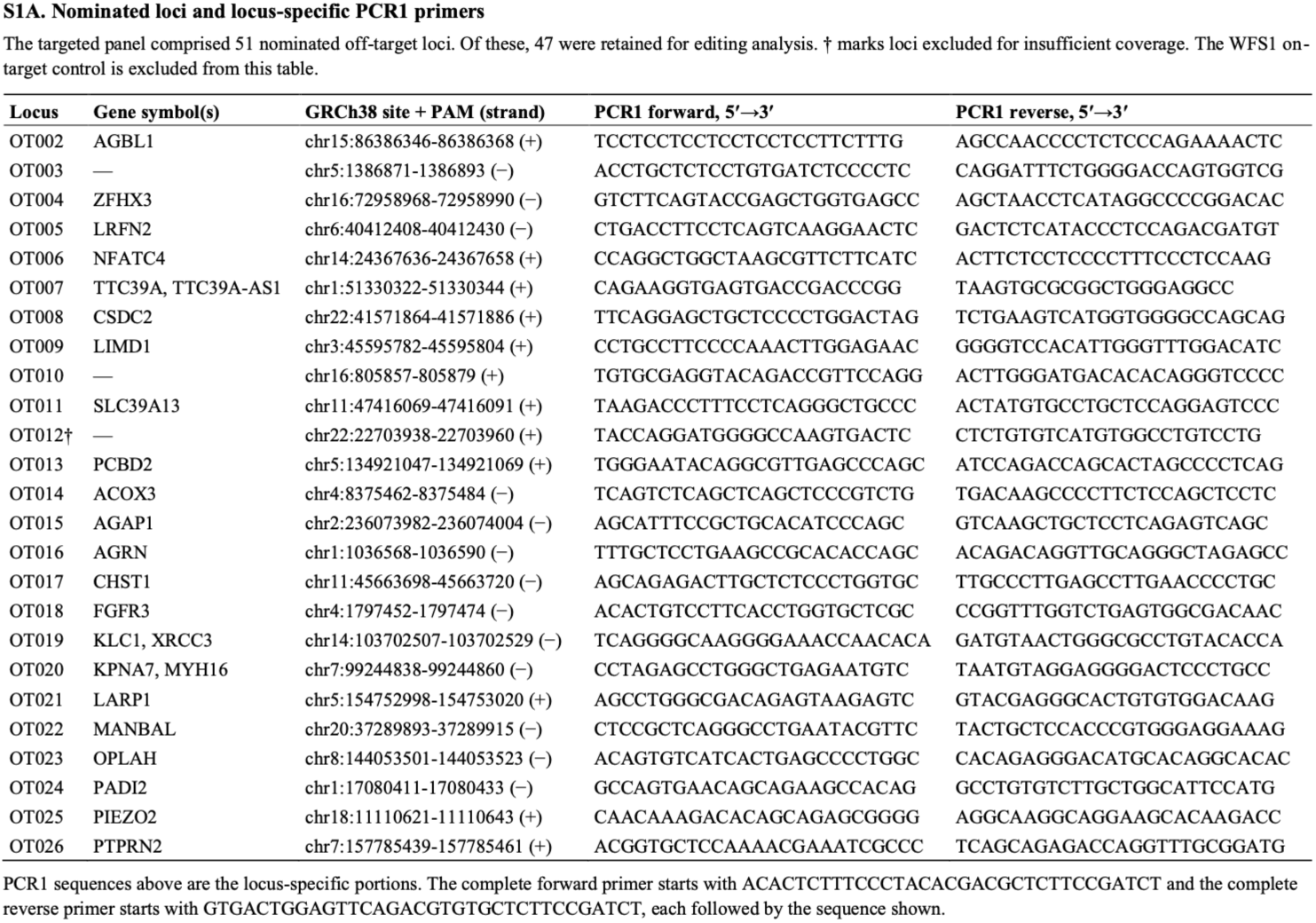
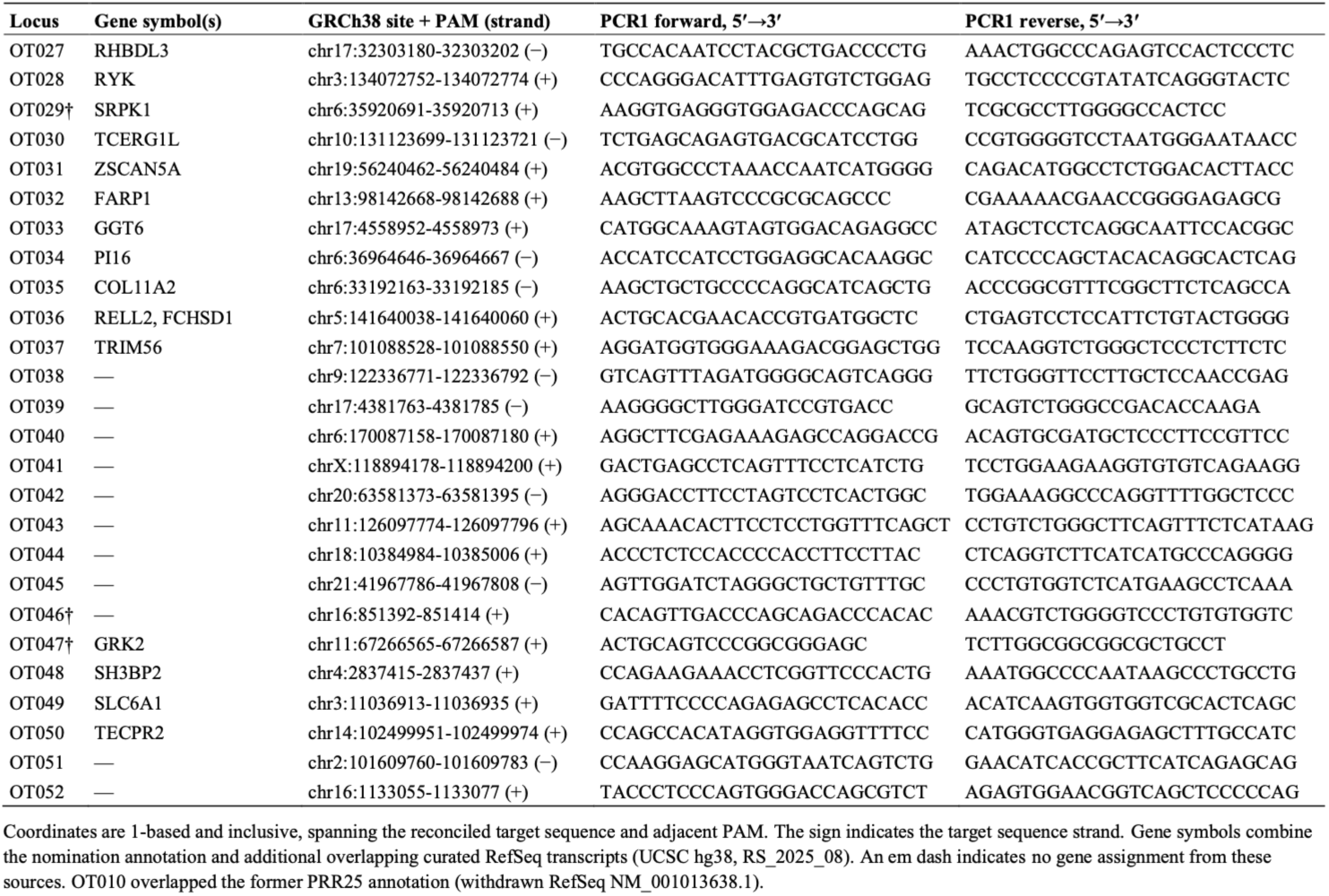
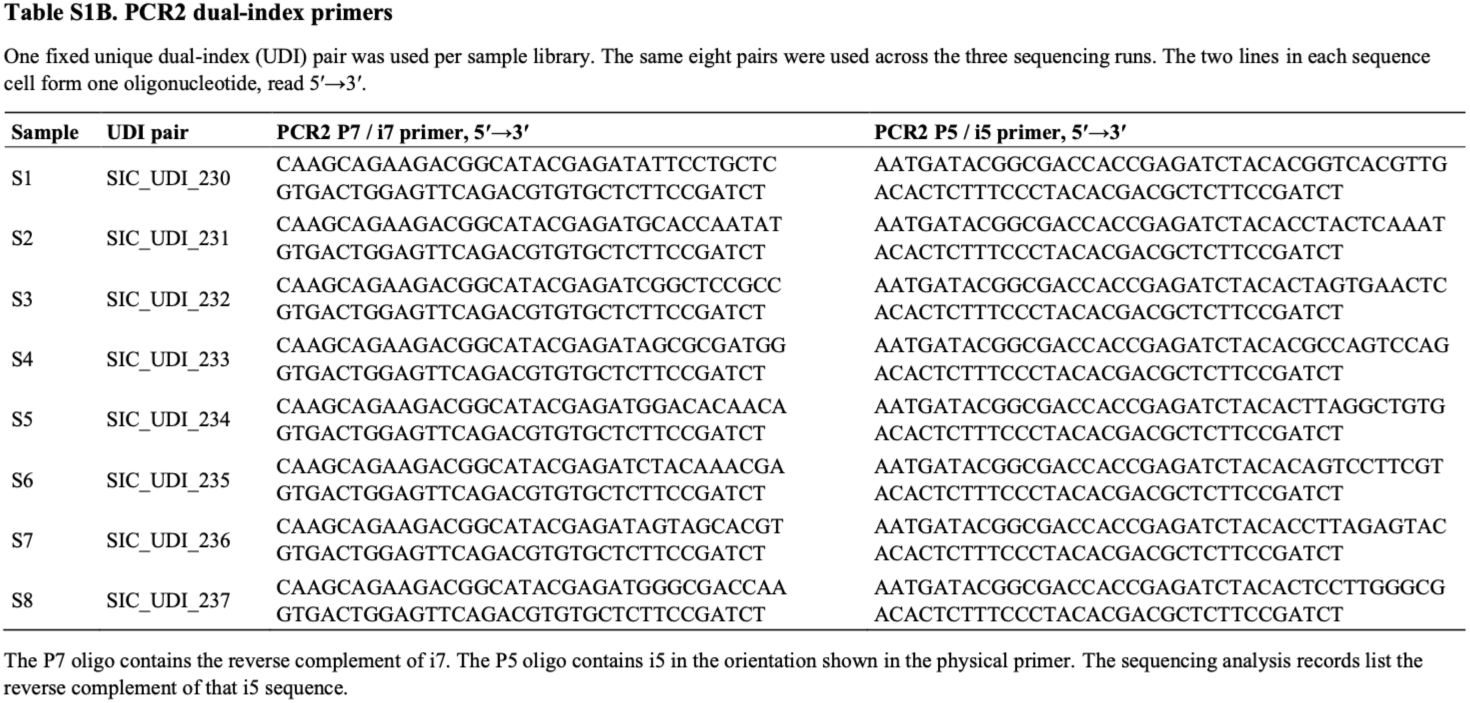
Nominated off-target loci and amplicon primers. A, All candidate off-target loci nominated for the *WFS1* p.Arg558Cys SpCas9 guide, listing genomic coordinates, strand, gene assignment and genomic annotation, the minimum mismatch count reported by any nominating tool, the assigned priority tier, the amplification and coverage outcome, and the locus-specific first-round PCR primers. The 51 Tier 1 candidates selected for targeted sequencing are indicated, together with the four loci, OT012, OT029, OT046 and OT047, that were excluded for inadequate amplification or coverage, leaving 47 loci quantified. B, Unique dual-index primer pairs used in the second round of PCR to barcode each sample library for Illumina sequencing.

